# Sleep disruption lowers the threshold for aggression by weakening serotonergic restraint of the lateral septum

**DOI:** 10.64898/2026.12.02.770870

**Authors:** Ja Eun Choi, May Wang, Christine Egebjerg, Troy Harris, Barbara Klein, Jennifer S. Lin, Yeonseo Choo, Hadar Segal-Gavish, Charlotte E Luff, Oscar Gonzalez, Laramie Duncan, Luis de Lecea, Neir Eshel

## Abstract

Sleep disruption impairs emotional regulation and amplifies irritability and aggression, yet the neural mechanisms linking sleep loss to aggression are not understood. Here, we discover that repeated sleep disruption weakens a serotonergic pathway from the median raphe nucleus (MRN) to the ventral lateral septum (LSv), thus lifting a brake on aggression. Human genetics and activity-based screening converge on LSv as a candidate node at the interface of sleep loss and aggression. Sleep disruption produces sustained LSv hyperactivity, in part by blunting inputs from MRN serotonin neurons (MRN^SERT^). Inhibiting LSv, exciting MRN^SERT^, or stimulating MRN^SERT^-LSv projections all mitigate sleep disruption-induced aggression. Finally, Shank3^+/-^ mice, an autism-relevant model with known sleep disturbances, recapitulate the neural abnormalities of sleep-disrupted wildtype mice, displaying heightened aggression that can be rescued through circuit-targeted interventions. Together, these findings identify serotonergic restraint of LSv as a sleep-sensitive mechanism that controls aggression thresholds across environmental and genetic perturbations.

## Introduction

Sleep disruption is pervasive in modern society and recognized as a major threat to physical and mental health^1–3^. Although accumulating evidence has revealed the brain-wide molecular and metabolic repercussions of sleep disruption^4,5^, the neural pathways that translate sleep disruption to social and emotional deficits are poorly understood.

One of the most destructive consequences of sleep loss is an increase in irritability and aggression. Behaviorally, this association is commonly observed across humans^6,7^ and non-human species^8–10^ and may be particularly relevant to autism spectrum disorder (ASD), in which both sleep disturbance and aggression are significant clinical concerns^11–18^. Despite this behavioral association, the neural mechanisms linking sleep disruption to aggression remain largely unknown. This lack of mechanistic understanding prevents the development of targeted and effective treatments.

Prior work has identified a distributed network of neural nodes that influence whether an animal will engage in aggression^19–21^. The lateral septum (LS) and serotonin are two such nodes, with decades of studies implicating each one as a neural brake on aggression. Beginning in the 1950s, lesion studies showed that septal damage can produce profound hyperaggression, a phenotype termed “septal rage”^22–24^. In parallel, reduced serotonergic function has long been associated with impulsive and aggressive behavior, beginning with studies linking low serotonin metabolite levels to aggression in humans^25^ and subsequently extending across species and experimental paradigms^26–29^. To our knowledge, these two nodes have not previously been linked to one another or to sleep disruption.

Here we discover a serotonergic circuit from the median raphe nucleus (MRN) to the lateral septum (LS) that normally restrains aggression but loses this capacity after sleep disruption, therefore lifting the brake on aggression. Combining human genetics and activity-based screening, we first identify the ventral LS (LSv) as a candidate node at the interface of sleep and aggression. We then show that mild, repeated sleep disruption produces sustained LSv hyperactivity even after recovery sleep, in part due to blunted MRN serotonin inputs. Suppressing LSv activity, restoring MRN serotonergic activity, or directly stimulating the MRN^SERT^-LSv projection attenuates sleep disruption-induced aggression. Finally, we find that Shank3^+/−^ mice, an autism-relevant genetic model with known sleep deficits, exhibit both heightened baseline aggression and strikingly similar deficits in the raphe-septal circuit. Targeting either LSv or MRN serotonergic neurons reduces aggression in these mice. Together, these findings define a raphe-septal circuit through which disrupted sleep lowers the threshold for aggression and reveal that a similar circuit state emerges following a genetic perturbation relevant to autism.

## Results

### Repeated mild sleep disruption selectively increases aggressive behavior

To explore how sleep disruption alters aggression, we adapted the ‘gentle touch’ sleep disruption paradigm^30–35^, in which gentle taps prevented mice from sleeping for three consecutive hours early in the light phase (zeitgeber time 2–5; ZT2–ZT5, Figure 1A). EEG/EMG recordings confirmed increased wakefulness and reduced NREM and REM sleep during this three-hour window (Figures 1B, C and S1A-S1D), with largely normal sleep parameters outside the window (Figures S1E-S1L).

**Figure 1.**
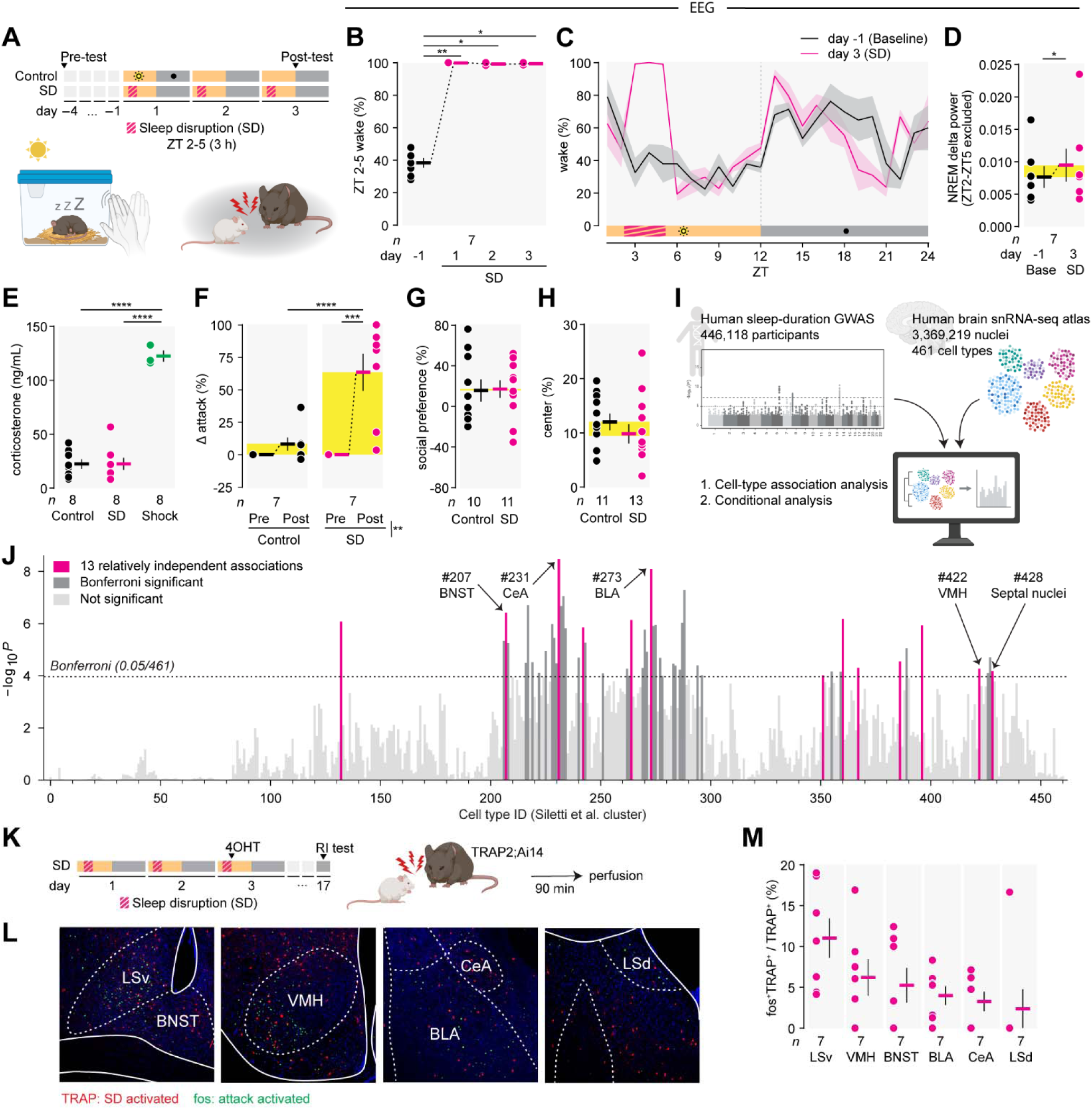
Mild repeated sleep disruption increases aggression and converges on the LSv. (A) Schematic of the mild sleep disruption (SD) and behavioral testing paradigm. (B) Percentage of time spent awake during ZT2–5 on the baseline day and across three days of sleep disruption (SD1-SD3). Friedman test, Friedman statistic = 14.64, *P* = 0.0022. Dunn’s multiple-comparisons test: baseline versus SD1, *P* = 0.0013; baseline versus SD2, *P* = 0.0389; baseline versus SD3, *P* = 0.0214. (C) Percentage of time spent awake over 24 h at baseline and on day 3 of sleep disruption. (D) NREM delta power at baseline and on SD, excluding the ZT2–5 disruption period. Two-tailed Wilcoxon matched-pairs signed-rank test, W = 26.0, *P* = 0.0312. (E) Serum corticosterone levels in control, sleep-disrupted, and foot-shock groups. One-way ANOVA, Tukey’s multiple-comparisons test, F_2,16_ = 69.34, *P* < 0.0001. Control versus SD, *P* > 0.9999; control versus foot shock, *P* < 0.0001; SD versus foot shock, *P* < 0.0001. (F) Change in attack percentage from pre-test to post-test in control and sleep-disrupted mice. Two-way repeated-measures ANOVA: Pre/Post × Group interaction, F_1,12_ = 13.37, *P* = 0.0033; Pre/Post, F_1,12_ = 22.39, *P* = 0.0005; Group, F_1,12_ = 13.37, *P* = 0.0033. Šídák’s multiple-comparisons test: post-test control vs. sleep-disrupted, *P* < 0.0001; sleep-disrupted pre- vs. post-test, *P* = 0.0001; all other comparisons ns. (G) Social preference in the three-chamber test in control and sleep-disrupted mice. Two-tailed unpaired t-test, t_17.35_ = 0.09896, *P* = 0.9223. (H) Percentage of time spent in the center during the open field test in control and sleep-disrupted mice. Two-tailed Mann–Whitney test, U = 54, *P* = 0.3311. (I) Schematic of the human sleep-duration GWAS and cell-type association analysis. (J) Association of 461 adult human brain cell types with sleep duration. Bar height represents −log10(P) from the MAGMA gene-property analysis. Dark gray bars indicate cell types significant after Bonferroni correction (P < 0.05/461), and pink bars indicate the 13 relatively independent cell-type associations retained after conditional analysis. Light gray bars indicate non-significant cell types; the dashed line marks the Bonferroni significance threshold. Selected candidate cell types corresponding to aggression-related brain regions are annotated above the plot. (K) Experimental timeline for TRAP labeling following sleep disruption and assessment of reactivation during a later resident-intruder test. (L) Representative images of TRAP-labeled neurons (red), c-fos-positive neurons (green), and their overlap across candidate brain regions. (M) Percentage of TRAP-labeled neurons that were c-fos positive following the resident-intruder test. SD refers to day 3 of sleep disruption unless otherwise indicated.

Aiming to mimic the type of repeated, mild sleep disturbance that is most often reported in clinical settings^36^, we repeated this intervention for three consecutive days. By day 3, mice exhibited elevated NREM delta power, indicating residual sleep pressure (Figure 1D), even though our gentle manipulation did not affect stress hormone levels (Figure 1E). We then assessed the behavioral consequences of mild, repeated sleep disruption using a battery of behavioral measures, including the resident-intruder, three-chamber sociability, and open field tests. All tests were performed in the late light phase to early dark phase, after 5-6 h of recovery sleep. Sleep-disrupted mice showed striking increases in aggression relative to controls (Figures 1F, S2A and S2B), whereas locomotor activity, social preference, and anxiety-related behavior were unchanged (Figures 1G, H, S2C and S2D). The increased aggression was transient, returning to baseline after 2 days with no sleep disruption (Figure S2E). Thus, we validated a paradigm that induces hyper-aggressiveness after repeated, mild sleep disruption, without the nonselective locomotor changes often observed in the setting of total sleep deprivation^8^.

### Human genetic analysis implicates septal cell type in sleep duration

To gain a human genetic perspective on the biology of sleep disruption, we searched for human brain cell types that preferentially express genes associated with sleep duration (Figure 1I). Using a previously described cell-type association framework^37^, we analyzed published sleep-duration GWAS data^38^ together with a brain-wide single-nucleus RNA-sequencing atlas of the postmortem adult human brain^39^. Fifty of the 461 human brain cell types were significantly associated with sleep duration after Bonferroni correction. We next performed conditional analyses across all 50 significant cell types to identify a subset of relatively independent cell-type associations after conditioning on the gene-expression profiles of other significant cell types. This analysis identified 13 relatively independent cell-type associations (Figure 1J, Supplementary Table 1), each of which was overrepresented in specific brain regions. For example, cell type 428 (P = 6.56 x 10^-5^), a GABAergic neuronal population, was most overrepresented in the septal nuclei dissection.

To screen the brain regions highlighted by human genetics and determine whether they showed overlapping activity during sleep disruption and aggression, we used TRAP2;Ai14 mice^40^ to label neurons activated by our sleep disruption protocol and then stained for c-fos expression to measure these neurons’ reactivation during a later resident-intruder encounter (Figure 1K). From the 13 relatively independent cell-type associations, we prioritized candidate regions with established roles in aggression, including the LS, bed nucleus of the stria terminalis (BNST), central amygdala (CeA), basolateral amygdala (BLA), and ventromedial hypothalamus (VMH). Because activity within the LS showed a pronounced dorsal-ventral gradient, consistent with prior work demonstrating functional organization along the LS dorsoventral axis^41,42^, we analyzed the dorsal (LSd) and ventral (LSv) LS subdivisions separately. Among all the regions examined, the LSv showed the greatest overlap between TRAPed neurons and attack-induced c-fos (Figures 1L and 1M), narrowing our subsequent analyses to the LSv.

### Sleep disruption induces sustained hyperactivity in the ventral lateral septum

Having revealed the LS (and particularly, the LSv) as a candidate node at the interface of sleep disruption and aggression, we further characterized the activity dynamics within this region during and after sleep disruption. We collected brains at two time points, ZT6 and ZT12, and performed c-fos immunohistochemistry (Figure 2A). ZT6 was chosen to capture neuronal activation immediately after the sleep disruption period, whereas ZT12 was selected to assess neural activity after 6 h of recovery sleep, which is when we generally tested for aggression. Relative to controls, sleep-disrupted mice had more c-fos-positive neurons in LSv at ZT6, immediately after sleep disruption (Figures 2B and 2C). This elevation persisted at ZT12, despite the intervening recovery period (Figures 2D and 2E). In contrast, c-fos expression in LSd was unchanged at both time points (Figures 2C and 2E), suggesting a subregion-specific effect of sleep disruption within the LS.

**Figure 2.**
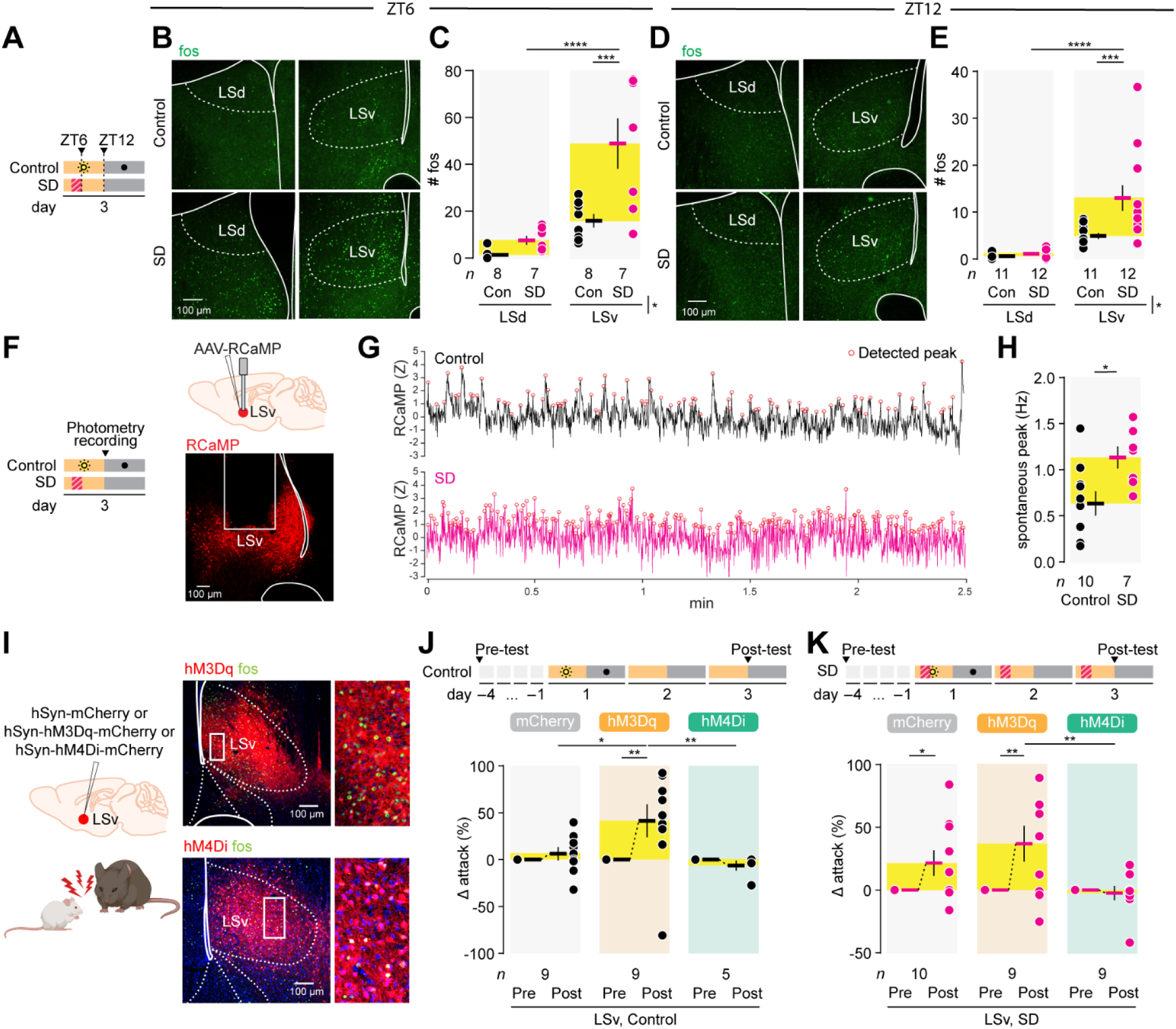
Sleep disruption induces sustained LSv hyperactivity that promotes aggression. (A) Timeline of brain collection for fos analysis. (B) Representative images of fos expression in the LSd and LSv of control and sleep-disrupted mice at ZT6. (C) Number of fos-positive cells in the LSd and LSv of control (SD−) and sleep-disrupted (SD+) mice at ZT6. Two-way ANOVA: Subregion × Group interaction, F_1,26_ = 6.304, *P* = 0.0186; Subregion, F_1,26_ = 27.46, *P* < 0.0001; Group, F_1,26_ = 13.55, *P* = 0.0011. Šídák’s multiple-comparisons test: LSv SD− vs. SD+, *P* = 0.0003; SD+ LSd vs. LSv, *P* < 0.0001; all other comparisons ns. (D) Representative images of fos expression in the LSd and LSv of control and sleep-disrupted mice at ZT12. (E) Number of fos-positive cells in the LSd and LSv of control (SD−) and sleep-disrupted (SD+) mice at ZT12. Two-way ANOVA: Subregion × Group interaction, F_1,42_ = 6.706, *P* = 0.0131; Subregion, F_1,42_ = 30.61, *P* < 0.0001; Group, F_1,42_ = 8.610, *P* = 0.0054. Šídák’s multiple-comparisons test: LSv SD− vs. SD+, *P* = 0.0007; SD+ LSd vs. LSv, *P* < 0.0001; all other comparisons ns. (F) Experimental timeline, schematic of RCaMP expression and fiber placement in the LSv, and representative image of the recording site. (G) Representative baseline RCaMP traces from control and sleep-disrupted mice. Detected calcium peaks are indicated by red circles. (H) Frequency of spontaneous calcium peaks in control and sleep-disrupted mice. Two-tailed Mann–Whitney test, U = 11, *P* = 0.0185. (I) Schematic of chemogenetic manipulation of LSv neurons and representative images of hM3Dq- and hM4Di-expressing LSv neurons. (J) Change in attack percentage in control mice expressing mCherry, hM3Dq, or hM4Di. Two-way repeated-measures ANOVA, Pre/Post × Group interaction, F_2,20_ = 3.443, *P* = 0.0519; Pre/Post, F_1,20_ = 3.102, *P* = 0.0935; Group, F_2,20_ = 3.443, *P* = 0.0519. Tukey’s multiple-comparisons test: mCherry pre-test versus post-test, *P* = 0.6057; hM3Dq pre-test versus post-test, *P* = 0.0027; hM4Di pre-test versus post-test, *P* = 0.7062; pre-test mCherry versus hM3Dq, *P* > 0.9999; mCherry versus hM4Di, *P* > 0.9999; hM3Dq versus hM4Di, *P* > 0.9999; post-test mCherry versus hM3Dq, *P* = 0.0164; mCherry versus hM4Di, *P* = 0.6578; hM3Dq versus hM4Di, *P* = 0.0053. (K) Change in attack percentage in sleep-disrupted mice expressing mCherry, hM3Dq, or hM4Di. Two-way repeated-measures ANOVA, Pre/Post × Group interaction, F_2,25_ = 3.389, *P* = 0.0498; Pre/Post, F_1,25_ = 9.279, *P* = 0.0054; Group, F_2,25_ = 3.389, *P* = 0.0498. Tukey’s multiple-comparisons test: pre-test mCherry versus hM3Dq, *P* > 0.9999; mCherry versus hM4Di, *P* > 0.9999; hM3Dq versus hM4Di, *P* > 0.9999; post-test mCherry versus hM3Dq, *P* = 0.3117; mCherry versus hM4Di, *P* = 0.0691; hM3Dq versus hM4Di, *P* = 0.0018; mCherry pre-test versus post-test, *P* = 0.0464; hM3Dq pre-test versus post-test, *P* = 0.0021; hM4Di pre-test versus post-test, *P* = 0.8224. SD refers to day 3 of sleep disruption unless otherwise indicated.

To confirm our c-fos findings, we prepared mice with the calcium indicator RCaMP in LSv and used fiber photometry to record calcium activity at ZT12 in both sleep-disrupted mice and controls (Figure 2F). Consistent with our c-fos results, this experiment revealed a higher frequency of spontaneous calcium peaks in the LSv of sleep-disrupted mice compared to controls (Figure 2G and 2H). Together, these results imply that sleep disruption leads to persistent LSv hyperactivity even after 5-6 hours of recovery sleep.

### LS subregions bidirectionally regulate aggressive behavior

Because LSd and LSv exhibited distinct activity patterns following sleep disruption, we examined whether these subregions make differential contributions to aggression. We bilaterally injected hM3Dq-mCherry, hM4Di-mCherry, or mCherry control virus into either LSd or LSv, and explored how chemogenetic activation or inhibition of these subregions affected aggressive behavior (Figure 2I). Although previous studies have shown that inhibition of the lateral septum as a whole increases attack behavior^22,23^, the contributions of individual LS subregions remain unclear. Consistent with prior “septal rage” literature, we found that LSd inhibition increased attack behavior (Figures S3A and S3B). The LSv, however, showed the opposite phenotype. There, chemogenetic activation increased attack behavior, mimicking the effect of sleep disruption (Figures 2J and S3C). We conclude that LSd and LSv exert opposing control over aggression, with LSd generally suppressing aggression and LSv generally promoting it.

Given that sleep disruption caused persistent increases in LSv activity, and that activating the LSv increased aggression, we hypothesized that suppressing LSv could prevent the escalation of aggression induced by sleep disruption. Indeed, we found that chemogenetic inhibition of LSv in sleep-disrupted mice abolished the increase in attack behavior, while sleep-disrupted mice expressing the mCherry control continued to show robust aggression (Figures 2K and S3D). Notably, further activation of LSv in sleep-disrupted mice did not further increase attack, suggesting that sleep disruption may occlude the behavioral effect of LSv activation. In both regions, chemogenetic manipulations had no effect on anxiety-related behavior or locomotor velocity (Figures S3E-S3J). Together, these results identify LSv hyperactivity as a key substrate for the expression of aggression and its exacerbation by sleep disruption.

### Median raphe serotonergic neurons preferentially innervate the ventral lateral septum

How does sleep disruption lead to persistently enhanced neural activity in the LSv? To identify candidate upstream regulators, we focused on the serotonergic system, which is primed to regulate neural activity at long timescales^43–45^, has long been associated with aggression control^26–29^, and is highly sensitive to sleep loss^46^. Moreover, the LS is densely innervated by serotonergic projections and expresses multiple serotonin receptors^47–49^, although it is unknown if serotonergic input to the LS regulates aggression.

In addition to these hints from prior literature, serotonin also emerged as a plausible candidate from our human genetics analysis. Among the 13 sleep-duration cell types (Figure 1J), one had a strong serotonergic molecular signature. Cell type 396 (P = 1.17 x 10^-6^), although not originally annotated as serotonergic in the atlas, ranked second of all 461 cell types for expression specificity of *FEV* and *TPH2*, 3rd for *SLC6A4*, and 4th for *DDC*, all serotonin-associated genes (Figures S4A-S4D).

To test whether the serotonin system could be involved in regulating LSv activity after sleep disruption, we first examined anatomic connectivity between the serotonin system and LSv. We injected retroAAV-mCherry into the LSv and collected slices of the two principal serotonergic nuclei, the dorsal raphe nucleus (DRN) and MRN, for further quantification (Figures 3A and 3B). The MRN contained more mCherry-positive neurons than the DRN (Figure 3C), suggesting that the MRN provides stronger input to the LSv. This observation is consistent with previous reports showing distinct projection patterns of the DRN and MRN, with MRN more strongly innervating the septo-hippocampal complex^50^.

**Figure 3.**
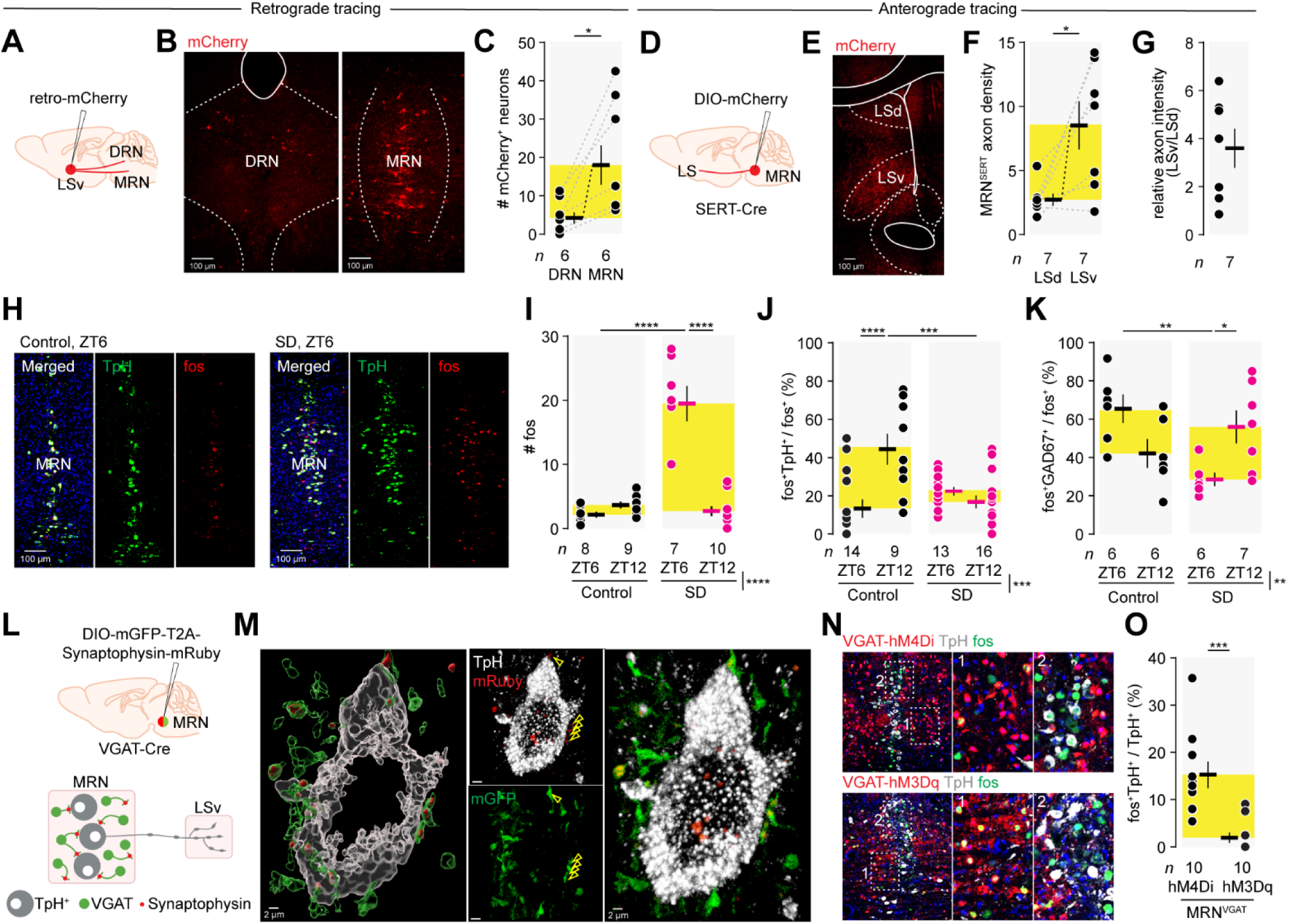
Sleep disruption blunts MRN serotonergic activity through enhanced local GABAergic inhibition. (A) Schematic of retrograde AAV injection into the LSv. (B) Representative images of retrogradely labeled mCherry-positive neurons in the DRN and MRN. Scale bars, 100 μm. (C) Number of mCherry-positive neurons in the DRN and MRN. Two-tailed Wilcoxon matched-pairs signed-rank test, W = 21.0, *P* = 0.0312. (D) Schematic of Cre-dependent AAV injection into the MRN of SERT-Cre mice. (E) Representative image of mCherry-expressing MRN serotonergic axons in the lateral septum. Scale bars, 100 μm. (F) MRN serotonergic axon density in the LSd and LSv. Two-tailed Wilcoxon matched-pairs signed-rank test, W = 26.0, *P* = 0.0312. (G) Relative MRN serotonergic axon density in the LSv compared with the LSd, calculated as LSv/LSd. (H) Representative images of TpH-positive neurons and fos expression in the MRN of control and sleep-disrupted mice at ZT6. Scale bars, 100 μm. (I) Number of fos-positive cells in the MRN of control and sleep-disrupted mice at ZT6 and ZT12. Two-way ANOVA: Time × Group interaction, F_1,30_ = 52.20, *P* < 0.0001; Time, F_1,30_ = 36.29, *P* < 0.0001; Group, F_1,30_ = 41.75, *P* < 0.0001. Šídák’s multiple-comparisons test: ZT6 control vs. sleep-disrupted, *P* < 0.0001; sleep-disrupted ZT6 vs. ZT12, *P* < 0.0001; all other comparisons ns. (J) Percentage of fos-positive cells that were TpH positive. Two-way ANOVA: Time × Group interaction, F_1,30_ = 6.809, *P* = 0.0140; Time, F_1,30_ = 3.090, *P* = 0.0890; Group, F_1,30_ = 3.270, *P* = 0.0806. Šídák’s multiple-comparisons test: ZT12 SD− vs. SD+, *P* = 0.0047; control ZT6 vs. ZT12, *P* = 0.0081; all other comparisons ns. (K) Percentage of fos-positive cells that were GAD67 positive in control and sleep-disrupted mice at ZT6 and ZT12. Two-way ANOVA: ZT × Group interaction, F_1,21_ = 12.33, *P* = 0.0021; ZT, F_1,21_ = 2.535, *P* = 0.1263; Group, F_1,21_ = 0.07804, *P* = 0.7827. Šídák’s multiple-comparisons test: control ZT6 vs. ZT12, *P* = 0.0702; sleep-disrupted ZT6 vs. ZT12, *P* = 0.0249; ZT6 control vs. sleep-disrupted, *P* = 0.0038; ZT12 control vs. sleep-disrupted, *P* = 0.3298. (L) Schematic of Cre-dependent mGFP-synaptophysin-mRuby expression in the MRN of VGAT-Cre mice and illustration of local MRN GABAergic-serotonergic circuit. (M) High-magnification representative image of a single TpH-positive neuron with nearby VGAT-mGFP-positive processes and synaptophysin-mRuby puncta. Yellow arrowheads indicate synaptophysin-mRuby puncta in close apposition to the TpH-positive neuron. Scale bars, 2 μm. (N) Representative images of hM4Di- or hM3Dq-expressing VGAT neurons (red), TpH-positive neurons (white), and fos signal (green). (O) Percentage of fos-positive cells that were TpH positive in MRN VGAT-hM4Di and VGAT-hM3Dq mice. Two-tailed Mann-Whitney test, U = 4, *P* = 0.0001. Each dot represents one brain section; 3 mice were analyzed per group (N = 3 mice, n = 10 sections per group). SD refers to day 3 of sleep disruption unless otherwise indicated.

The DRN and MRN, however, contain multiple other cell types in addition to serotonin neurons. To define serotonergic projections more specifically, we injected DIO-eYFP into the DRN and DIO-mCherry into the MRN of SERT-Cre mice (Figure S5A and S5B) and examined anterograde projections. MRN^SERT^ axons were densely distributed throughout the lateral septum, whereas DRN^SERT^ axons were preferentially observed in the nearby nucleus accumbens (NAc) and BNST (Figure S5C). Within the lateral septum, MRN^SERT^ axonal density was significantly higher in LSv than in LSd (Figures 3D-3G), suggesting that serotonin might act in a graded fashion across the dorsal-ventral axis of the LS, with a stronger influence on the LSv. This graded serotonergic input might explain why LSv is more sensitive to sleep disruption than LSd (Figures 2C and 2E).

### Sleep disruption blunts activity dynamics in MRN serotonergic neurons

Having identified the MRN as the major source of serotonin inputs to the LSv, we asked how sleep disruption alters MRN activity. Following 3 days of mild sleep disruption, we collected brain samples and quantified c-fos-positive neurons in the MRN at ZT6 and ZT12 (Figure 3H). While control mice showed similar levels of activity in the MRN from ZT6 to ZT12, sleep-disrupted mice showed a large elevation at ZT6, which reduced to baseline levels by ZT12 (Figure 3I). Because this analysis included all cell types in the MRN, we next examined serotonin neurons specifically, identified by colocalization between fos and tryptophan hydroxylase (TpH), the rate-limiting enzyme in serotonin synthesis. In control mice, the proportion of TpH-positive neurons expressing fos increased from ZT6 to ZT12 (Figure 3J), consistent with prior reports showing higher serotonergic activity during wake periods^51,52^. In sleep-disrupted mice, however, this normal increase was absent, resulting in reduced serotonergic recruitment at ZT12 (Figure 3J). Together with prior findings that sleep disruption can desensitize the serotonin system^53,54^, these results suggest that repeated sleep disruption blunts the normal rise in MRN serotonergic activity from ZT6 to ZT12, leaving a diminished serotonergic signal at the time we observed heightened aggression.

### Enhanced local GABAergic inhibition contributes to blunted MRN serotonergic activity after sleep disruption

We next asked what mechanism might drive the altered activity of MRN serotonergic neurons following sleep disruption. GABAergic neurons make up a major proportion of the MRN, and pharmacological studies have suggested that GABAergic signaling can suppress serotonin neurons^55,56^. However, whether local MRN GABAergic neurons directly regulate serotonergic activity has remained unclear. We therefore examined whether MRN GABAergic activity was altered by sleep disruption by quantifying c-fos expression in GAD67-positive neurons. Sleep disruption reversed the normal temporal pattern of GABAergic recruitment across the recovery period: control mice showed declining GAD67-positive recruitment from ZT6 to ZT12, whereas sleep-disrupted mice showed the opposite pattern (Figure 3K). This temporal profile is in direct contrast with the dynamics of MRN serotonergic neurons after sleep disruption (Figure 3J), suggesting that altered local GABAergic regulation may contribute to disrupted serotonergic activity dynamics.

To more directly determine whether local MRN GABAergic neurons can regulate serotonergic neurons, we performed anatomical and functional experiments. First, we expressed Cre-dependent mGFP-synaptophysin-mRuby in the MRN of VGAT-Cre mice, labeling GABAergic processes in green and presynaptic boutons in red, and visualized serotonergic neurons by immunostaining for TpH (Figure 3L). Synaptophysin-mRuby-positive puncta were observed in close apposition to TpH-positive serotonergic cell bodies (Figure 3M), supporting the presence of local VGAT-derived presynaptic inputs onto MRN serotonergic neurons.

Next, we bidirectionally manipulated MRN VGAT neurons using chemogenetics. We expressed hM3Dq or hM4Di in the MRN of VGAT-Cre mice and quantified c-fos expression in TpH-positive neurons. Activation of MRN GABAergic neurons reduced serotonergic c-fos expression, whereas inhibition increased it (Figures 3N and 3O), providing cell-type-specific evidence that local MRN GABAergic neurons bidirectionally regulate serotonergic activity in vivo. Together, these anatomical and functional findings identify a local GABAergic regulatory mechanism within the MRN and suggest that its altered recruitment following sleep disruption contributes to the blunted temporal dynamics of MRN serotonergic neurons.

### MRN serotonergic input to the LSv suppress sleep disruption-induced aggression

We have shown that repeated sleep disruption triggers a reduction in MRN^SERT^ activity at ZT12, contrary to the increase in LSv activity at the same time. We therefore hypothesized that MRN^SERT^ neurons and LSv neurons may play opposing functional roles when it comes to aggression after sleep disruption. To test this hypothesis, we prepared cohorts of mice with chemogenetic actuators in MRN^SERT^ neurons (Figure 4A) and asked how manipulation of these cells affected aggression at baseline and following sleep disruption (Figure 4B). In control, non-sleep-disturbed mice, inhibition of MRN^SERT^ neurons increased aggression, mimicking the behavioral effects of sleep disruption (Figures 4C, 4D and S6A), while leaving social preference unchanged (Figure S6B). Activation of MRN^SERT^ neurons under baseline conditions did not affect aggression (Figures 4C and 4D), possibly reflecting a floor effect given the low baseline levels of aggression in control mice.

**Figure 4.**
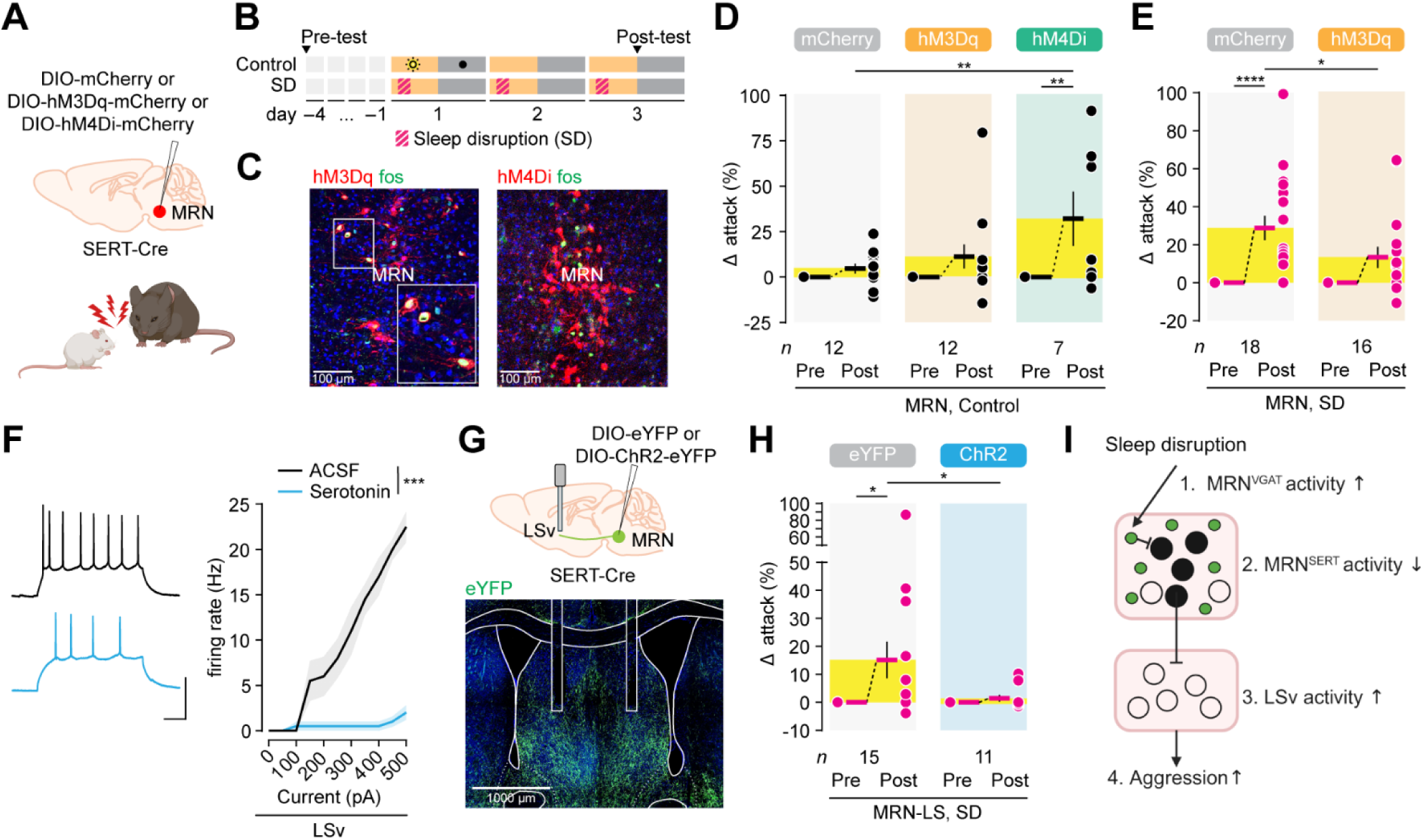
The MRN–LSv serotonergic pathway restrains sleep disruption-induced aggression. (A) Schematic of chemogenetic manipulation of MRN serotonergic neurons in SERT-Cre mice. (B) Experimental timeline for chemogenetic manipulation under control and sleep-disrupted conditions. (C) Representative images of viral expression in the MRN and fos expression following CNO administration. (D) Change in attack percentage from pre-test to post-test in control mice expressing mCherry, hM3Dq, or hM4Di. Two-way repeated-measures ANOVA: Virus × Pre/Post interaction, F_(2,29)_ = 2.893, *P* = 0.0715; Virus, F_(2,29)_ = 2.893, *P* = 0.0715; Pre/Post, F_(1,29)_ = 12.82, *P* = 0.0012. Šídák’s multiple-comparisons test: mCherry pre- vs. post-test, *P* = 0.8851; hM3Dq pre- vs. post-test, *P* = 0.2872; hM4Di pre- vs. post-test, *P* = 0.0047; pre-test mCherry vs. hM3Dq, P > 0.9999; mCherry vs. hM4Di, P > 0.9999; hM3Dq vs. hM4Di, *P* > 0.9999; post-test mCherry vs. hM3Dq, *P* = 0.9192; mCherry vs. hM4Di, *P* = 0.0084; hM3Dq vs. hM4Di, *P* = 0.0714. (E) Change in attack percentage in sleep-disrupted mice expressing mCherry or hM3Dq. Two-way repeated-measures ANOVA: Virus × Pre/Post interaction, F_1,32_ = 3.228, *P* = 0.0819; Virus, F_1,32_ = 3.228, *P* = 0.0819; Pre/Post, F_1,32_ = 24.34, *P* < 0.0001. Šídák’s multiple-comparisons test: mCherry pre- vs. post-test, *P* < 0.0001; hM3Dq pre- vs. post-test, *P* = 0.0759; pre-test mCherry vs. hM3Dq, *P* > 0.9999; post-test mCherry vs. hM3Dq, *P* = 0.0268. (F) Representative current-clamp traces of LSv neurons in ACSF (black) and serotonin (blue) at 500 pA. Scale bars, 0.1 s, 50 mV. Input-output relationship of LSv neuronal firing before and after 10 min serotonin application (25 µM). Two-way repeated-measures ANOVA with Geisser–Greenhouse correction, Current × Treatment interaction, F_2.039,6.116_ = 44.93, *P* = 0.0002; Current, F_1.538,4.615_ = 37.65, *P* = 0.0016; Treatment, F_1,3_ = 58.80, *P* = 0.0046. Šídák’s multiple-comparisons test. n = 4 cells from 3 mice. (G) Schematic of MRN^SERT^ axon stimulation in the LSv and representative image of viral expression and optic fiber placement. (H) Change in attack percentage in sleep-disrupted mice expressing eYFP or ChR2. Two-way repeated-measures ANOVA: Group × Pre/Post interaction, F_1,24_ = 3.127, *P* = 0.0897; Group, F_1,24_ = 4.602, *P* = 0.0423; Pre/Post, F_1,24_ = 3.127, *P* = 0.0897. Šídák’s multiple-comparisons test: pre-test eYFP vs. ChR2, *P* > 0.9999; post-test eYFP vs. ChR2, *P* = 0.0315; eYFP pre- vs. post-test, *P* = 0.0121; ChR2 pre- vs. post-test, *P* = 0.9624. (I) Summary model illustrating reduced MRN serotonergic activity and increased LSv activity following sleep disruption, shifting the circuit toward increased aggression. SD refers to day 3 of sleep disruption unless otherwise indicated.

Having established that sleep disruption blunts MRN^SERT^ activity and that MRN^SERT^ activity is anti-aggressive at baseline, we hypothesized that exciting MRN^SERT^ neurons should reverse the heightened aggression caused by sleep disruption. We prepared mice with the excitatory chemogenetic actuator hM3Dq or a control virus, sleep-disrupted them for three days, and then administered CNO at ZT12, shortly before measuring behavior. Sleep-disrupted mice expressing the control virus showed the expected increase in aggression, whereas chemogenetic activation of MRN^SERT^ neurons attenuated this escalation, consistent with our hypothesis (Figures 4E and S6C). Activation of MRN^SERT^ neurons did not affect anxiety-related behavior or locomotion (Figures S6D and S6E), suggesting that the anti-aggressive effect was not explained by a generalized suppression of behavior. Thus, restoring MRN^SERT^ activity is sufficient to constrain the increase in aggression produced by sleep disruption.

Thus far we have discovered opposing neural dynamics and functional roles of LSv and MRN^SERT^ neurons after sleep disruption. We therefore hypothesized that there might be an inhibitory relationship between these two nodes, with serotonin release from MRN acting to suppress LSv activity. Indeed, in acute LSv slices, bath application of serotonin significantly reduced neuronal firing across depolarizing current steps (Figure 4F). Similarly, when we chemogenetically activated MRN^SERT^ neurons *in vivo*, we found fewer c-fos-positive neurons in the LSv in mice randomized to receive CNO compared to saline (Figures S6F and S6G). These *ex vivo* and *in vivo* findings support an inhibitory influence of MRN serotonin on LSv neurons.

All of the observational and causal work thus far suggests a model in which MRN serotonergic input normally restrains aggression by suppressing LSv activity, but this restraint is lifted in the context of sleep disruption. To directly test whether the MRN^SERT^-LSv projection mediates this link between sleep loss and aggression, we used an optogenetic approach to selectively stimulate MRN^SERT^ axon terminals in the LSv after sleep disruption. In SERT-Cre mice, we expressed DIO-eYFP or DIO-ChR2-eYFP in the MRN and implanted bilateral optic fibers above the LSv for axonal stimulation during the resident-intruder test (Figure 4G). Consistent with our hypothesis, activation of the MRN^SERT^-LSv pathway completely prevented the sleep disruption-induced increase in aggression (Figure 4H and S6H), without affecting anxiety-related behavior or locomotion (Figures S6I and S6J). Together, these results identify the MRN^SERT^-LSv projection as a core circuit mechanism linking sleep disruption with aggression (Figure 4I).

### Sleep disruption reshapes lateral septal dynamics during social challenge

Thus far, we have shown that sleep disruption leads to lasting decreases in MRN^SERT^ activity and lasting increases in LSv activity, as measured by c-fos, and that manipulating this circuit bidirectionally regulates aggression. We next asked how serotonergic and LSv neural activity unfold in real time during social challenge and how these dynamics are altered by sleep disruption.

To enable real-time recordings, we implanted a fiberoptic in the LSv and used dual-color fiber photometry to measure serotonin levels with the fluorescent serotonin sensor GRAB-5HT^57^ and LSv neural activity with RCaMP, all while mice engaged in the resident-intruder assay (Figure 5A). When we introduced an intruder into the experimental mouse’s home cage, serotonin levels in the LSv showed a remarkable, minutes-long suppression (Figures 5B-5D). In contrast, LSv calcium activity rapidly increased following intruder entry (Figures 5E-5G). This pairing of serotonin suppression and LSv activation also occurred during each attack bout (Figures S7A-S7F).

**Figure 5.**
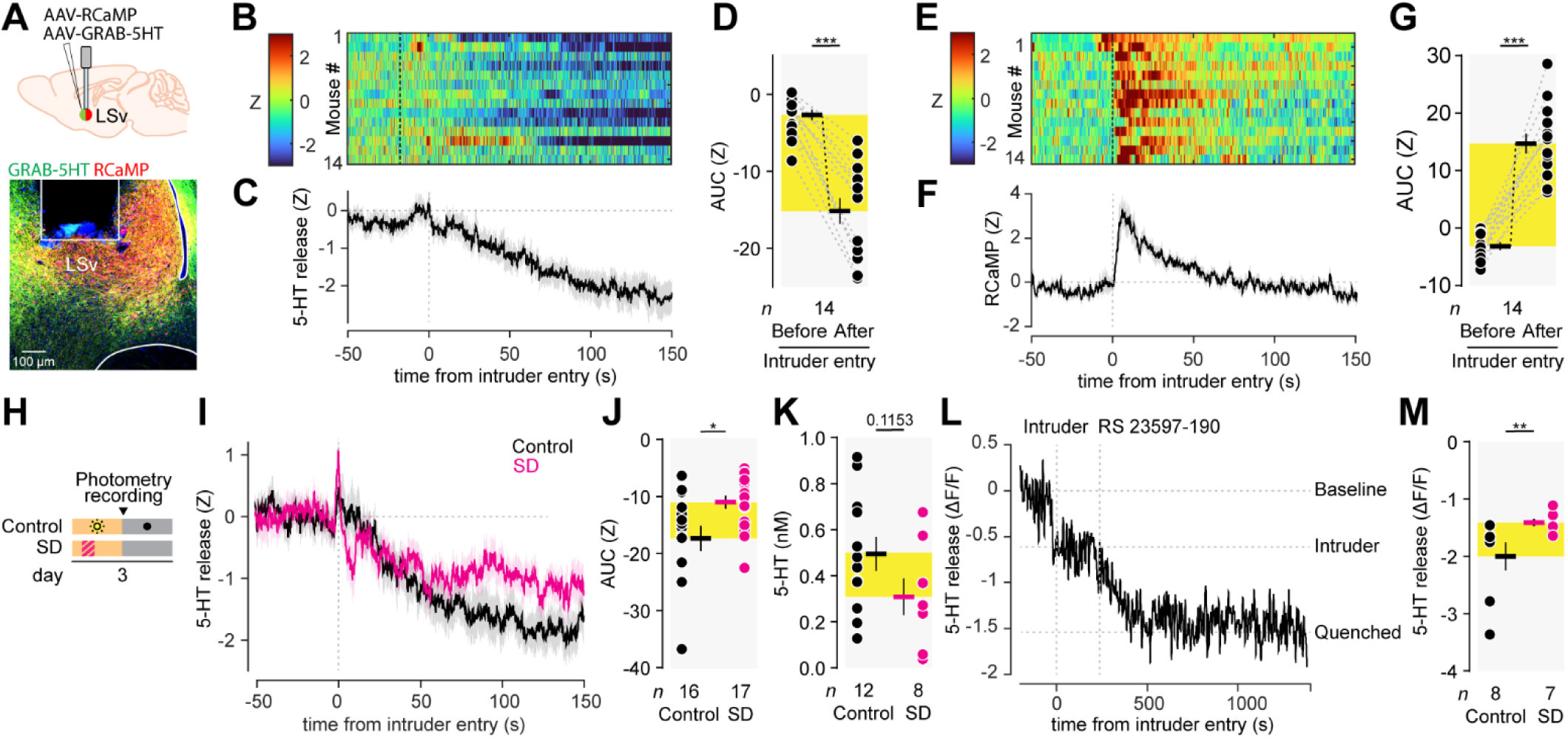
Sleep disruption alters LSv serotonergic signaling during social challenge. (A) Schematic of AAV injection and fiber implantation in the LSv, with a representative image of viral expression and fiber placement. (B) Heatmap showing LSv GRAB-5HT responses from individual mice during the resident-intruder test, aligned to intruder entry (dashed line). (C) Z-scored GRAB-5HT signal in the LSv during the resident-intruder test, aligned to intruder entry (n = 14 mice). (D) Area under the curve (AUC) of the GRAB-5HT signal before (−50 to 0 s) and after (0 to 150 s) intruder entry. Two-tailed Wilcoxon matched-pairs signed-rank test, W = −105.0, *P* = 0.0001. (E) Heatmap showing LSv RCaMP responses from individual mice during the resident-intruder test, aligned to intruder entry (dashed line). (F) Z-scored RCaMP signal in the LSv during the resident-intruder test, aligned to intruder entry (n = 14 mice). (G) AUC of the RCaMP signal before (−50 to 0 s) and after (0 to 50 s) intruder entry. Two-tailed Wilcoxon matched-pairs signed-rank test, W = 105.0, *P* = 0.0001. (H) Experimental timeline for photometry recordings in control and sleep-disrupted mice. (I) GRAB-5HT signal aligned to intruder entry in control and sleep-disrupted mice during the resident-intruder test. (J) AUC of the GRAB-5HT signal from 50 to 150 s after intruder entry in control and sleep-disrupted mice. Two-tailed Mann–Whitney test, U = 68, *P* = 0.0136. (K) Extracellular serotonin levels in the LS of control and sleep-disrupted mice measured by microdialysis. Two-tailed Mann–Whitney test, U = 27, *P* = 0.1153. (L) Representative GRAB-5HT trace showing baseline, intruder entry, and RS 23597-190 administration, aligned to intruder entry. (M) Quenching-induced change in GRAB-5HT fluorescence in control and sleep-disrupted mice. Two-tailed Mann–Whitney test, U = 2, *P* = 0.0012.

Following three days of sleep disruption, the prolonged suppression of serotonin signaling was attenuated, resulting in a smaller-magnitude intruder response (Figures 5H-5J). Given our prior observation of blunted MRN^SERT^ activity after sleep disruption (Figures 3J), we hypothesized that the smaller-magnitude suppression might reflect lower basal serotonergic tone in the LSv, which could reduce the dynamic range available for further suppression during social challenge. Since classic intensity-based fiber photometry recordings cannot resolve changes in basal serotonin levels^58^, we used two complementary approaches to estimate basal serotonergic tone after sleep disruption. First, we used microdialysis to measure serotonin concentrations in the LS at ZT12 in both sleep-disrupted and control animals. Consistent with our hypothesis, three days of mild sleep disruption produced a quantitative (although not statistically significant) reduction in serotonin concentrations in the LS (Figure 5K). These results likely underestimate the actual difference, since the 1 mm microdialysis membrane expanded beyond the LSv into other parts of the LS. Thus, we performed a second, complementary experiment, pairing photometry with pharmacology. We expressed GRAB-5HT in the LSv and implanted a fiber optic over the injection site. We then quenched GRAB sensor fluorescence with a serotonin receptor antagonist and quantified the decrease in fluorescence from the pre-quenching baseline, reasoning that a smaller quenching-induced decrease would be consistent with lesser basal sensor occupancy by serotonin. Indeed, sleep-disrupted mice showed a smaller quenching-induced decrease than control mice (Figures 5L and 5M), consistent with reduced basal serotonergic tone in the LSv. Together with the MRN c-fos and microdialysis findings, these measurements support a model in which sleep disruption lowers basal serotonergic tone while also blunting the dynamic serotonergic response to social challenge. Overall, our recordings and manipulations coalesce to suggest that sleep disruption disinhibits an MRN-LSv serotonergic circuit to increase aggressive behavior.

### Shank3 heterozygous mice exhibit elevated aggression and altered sleep physiology

Having identified the MRN^SERT^-LSv circuit as a regulator of sleep disruption-induced aggression, we next asked whether this mechanism is altered in an autism-relevant model. Both sleep abnormalities^11,17^ and aggression^12–16^ are common complaints in ASD, and there are hints in the clinical literature that the two symptoms correlate with one another^11–13,15^. Here we chose to examine mice with haploinsufficiency in the Shank3 gene, a monogenic cause of ASD and related neurodevelopmental disorders in humans^59–61^. Animal models with mutations in this gene have previously been shown to exhibit sleep deficits^62,63^ as well as increased aggression^64^.

Shank3^+/−^ mice displayed higher average attack behavior than wild-type (WT) littermates (Figures 6A, 6B, and S8A). Moreover, whereas WT mice tended to investigate the intruder directly before attack, Shank3^+/−^ mice showed a higher probability of attack without prior investigation (Figures 6C and 6D), suggesting a more abrupt, impulsive-like transition to aggression. Recent work has similarly highlighted the transition from investigation to attack as an important component of aggressive behavior^65^. In contrast, baseline investigatory behavior was not disrupted (Figure S8B), and aggression in Shank3^+/−^ mice was not correlated with sociability on a three-chamber social preference test (Figure S8C). Consistent with previous reports^66^, Shank3^+/−^ mice did not exhibit overt anxiety-related abnormalities (Figures S8D and S8E).

**Figure 6.**
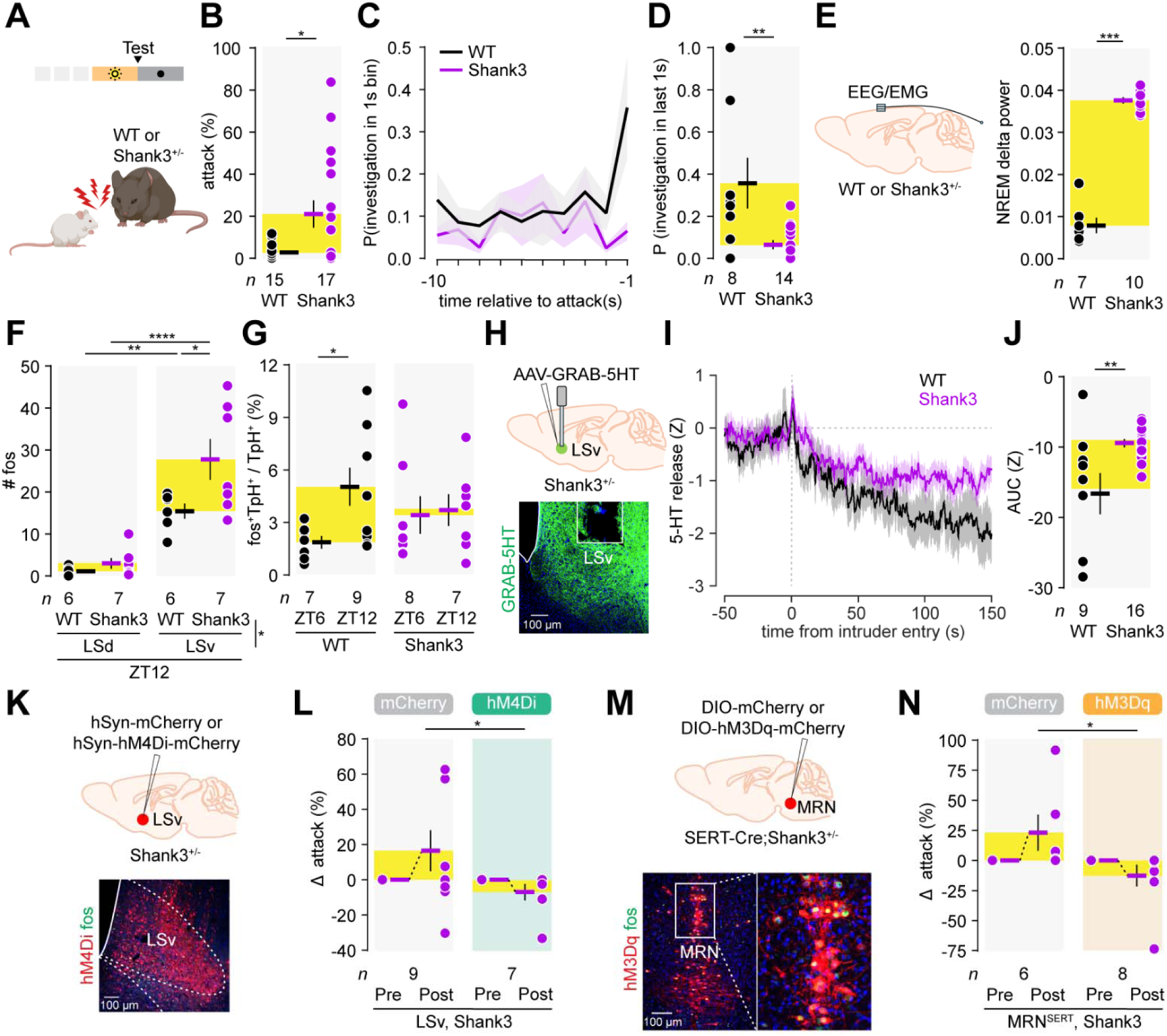
Shank3^+/−^ mice recapitulate sleep disruption-associated circuit dysfunction that regulates heightened aggression. (A) Experimental scheme for behavioral characterization of WT and Shank3^+/−^ mice. (B) Attack percentage in wild-type (WT) littermates and Shank3^+/−^ mice. Two-tailed Mann–Whitney test, U = 69.5, *P* = 0.0266. (C) Time course of investigation probability in 1-s bins relative to attack onset in WT and Shank3^+/−^ mice. Two-way repeated-measures ANOVA with Geisser–Greenhouse correction, Time × Genotype interaction, F_3.234,64.67_ = 1.547, *P* = 0.2082; Time, F_3.234,64.67_ = 1.586, *P* = 0.1984; genotype, F_1,20_ = 2.982, *P* = 0.0996. Šídák’s multiple-comparisons test. (D) Probability of investigation during the 1 s preceding attack in WT and Shank3^+/−^ mice. Two-tailed Mann–Whitney test, U = 17, *P* = 0.0048. (E) Experimental schematic for EEG/EMG recording in WT and Shank3^+/−^ mice and NREM delta power. Two-tailed Mann–Whitney test, U = 0, *P* = 0.0001. (F) Number of fos-positive cells in the LSd and LSv of WT and Shank3^+/−^ mice at ZT12. Two-way repeated-measures ANOVA: Subregion × Genotype interaction, F_1,11_ = 4.856, *P* = 0.0498; Subregion, F_1,11_ = 67.56, *P* < 0.0001; Genotype, F_1,11_ = 4.642, *P* = 0.0542. Šídák’s multiple-comparisons test: LSd WT vs. Shank3^+/−^, *P* = 0.8786; LSv WT vs. Shank3^+/−^, *P* = 0.0121; WT LSd vs. LSv, *P* = 0.0035; Shank3^+/−^ LSd vs. LSv, *P* < 0.0001. (G) Percentage of TpH-positive neurons expressing fos in WT and Shank3^+/−^ mice at ZT6 and ZT12. Two-way ANOVA: Time × Genotype interaction, F_1,27_ = 2.282, *P* = 0.1425; Genotype, F_1,27_ = 0.01317, *P* = 0.9095; Time, F_1,27_ = 3.258, *P* = 0.0823. Šídák’s multiple-comparisons test: WT ZT6 vs. ZT12, *P* = 0.0491; Shank3^+/−^ ZT6 vs. ZT12, *P* = 0.9740; ZT6 WT vs. Shank3^+/−^, *P* = 0.4622; ZT12 WT vs. Shank3^+/−^, *P* = 0.5458. (H) Schematic of AAV injection and fiber implantation in the LSv of Shank3^+/−^ mice, with a representative image of GRAB-5HT expression and fiber placement. (I) Z-scored GRAB-5HT signal in the LSv of WT and Shank3^+/−^ mice during the resident-intruder test, aligned to intruder entry. (J) AUC of the GRAB-5HT signal in WT and Shank3^+/−^ mice from 50 to 150 s after intruder entry. Two-tailed Mann–Whitney test, U = 27, *P* = 0.0096. (K) Schematic of AAV injection into the LSv of Shank3^+/−^ mice, with a representative image of hM4Di expression and fos immunostaining. (L) Change in attack percentage in Shank3^+/−^ mice expressing mCherry or hM4Di in the LSv. Two-way repeated-measures ANOVA: Pre/Post × Group interaction, F_1,14_ = 2.895, *P* = 0.1109; Pre/Post, F_1,14_ = 0.4915, *P* = 0.4947; Group, F_1,14_ = 2.895, *P* = 0.1109. Šídák’s multiple-comparisons test: pre-test mCherry vs. hM4Di, *P* > 0.9999; post-test mCherry vs. hM4Di, *P* = 0.0454; mCherry pre- vs. post-test, *P* = 0.1734; hM4Di pre- vs. post-test, *P* = 0.7654. (M) Schematic of AAV injection into the MRN of SERT-Cre;Shank3^+/−^ mice, with representative images of hM3Dq expression and fos immunostaining. (N) Change in attack percentage in SERT-Cre;Shank3^+/−^ mice expressing mCherry or hM3Dq in MRN serotonergic neurons. Two-way repeated-measures ANOVA: Pre/Post × Group interaction, F_1,12_ = 4.680, *P* = 0.0514; Pre/Post, F_1,12_ = 0.3994, *P* = 0.5393; Group, F_1,12_ = 4.680, *P* = 0.0514. Šídák’s multiple-comparisons test: pre-test mCherry vs. hM3Dq, *P* > 0.9999; post-test mCherry vs. hM3Dq, *P* = 0.0107; mCherry pre- vs. post-test, *P* = 0.1705; hM3Dq pre- vs. post-test, *P* = 0.4596.

Given the prominent sleep abnormalities associated with SHANK3 deficiency, we asked whether our Shank3^+/−^ mice, which have a larger deletion than the previously-examined strains^62,63^, also exhibited altered sleep physiology. We implanted EEG/EMG electrodes in WT and Shank3^+/−^ mice and recorded sleep/wake cycles. Shank3^+/−^ mice had significantly higher NREM delta power than the WT mice, indicating altered sleep physiology (Figure 6E).

Having found that Shank3^+/−^ mice have both increased aggression and disrupted sleep, we wondered if these phenotypes might correlate with one another. We took advantage of the fact that attack behavior was bimodally distributed: among 10 Shank3^+/−^ mice, 5 were non-aggressive and 5 were aggressive (Figures S9A and S9B). Relative to non-aggressive mice, aggressive Shank3^+/−^ mice showed increased transitions from NREM to REM and from REM to wake (Figures S9C and S9D), consistent with altered REM-related state transitions. Aggressive Shank3^+/−^ mice also showed a non-significant trend toward higher NREM delta power (Figure S9E). These features partially resembled the increased REM-related transitions observed in WT mice following sleep disruption (Figures 1D, S1K, and S1L). By contrast, transitions between wake and NREM were comparable between groups (Figures S9F and S9G), suggesting that the REM differences were not explained by a generalized increase in sleep/wake transitions. During the light phase, aggressive Shank3^+/−^ mice exhibited longer wake bout duration (Figures S9H-S9J), whereas during the dark phase they showed increased REM sleep percentage and a greater number of REM bouts, with no change in REM bout duration (Figures S9W-S9Y). Other wake-, NREM-, and REM-related measures were not significantly different between groups (Figures S9K-S9V). Together, these findings suggest that heightened aggression in Shank3^+/−^ mice is associated with selective alterations in sleep architecture, particularly REM-related state transitions and wake consolidation, although the small subgroup sizes warrant cautious interpretation.

### Shank3^+/−^ mice recapitulate sleep disruption-associated MRN-LSv circuit dysfuntion

Could the increased aggression in Shank3^+/−^ mice be explained by the same MRN-LSv circuit we identified in sleep-disrupted WT mice? We first used c-fos to compare LS and MRN activity in Shank3^+/−^ mice relative to WT littermates. Shank3^+/−^ mice showed increased c-fos expression in LSv (but not LSd) at both ZT6 and ZT12 (Figures 6F and S10A), indicating a persistent hyperactive state that resembles what we previously found in sleep-disrupted WT mice. Similarly, MRN serotonergic activity in Shank3^+/−^ mice failed to show the normal temporal increase from ZT6 to ZT12 (Figures 6G and S10B), again resembling the blunted MRN^SERT^ dynamics observed after sleep disruption. Finally, we used fiber photometry to record serotonin signaling in the LSv of Shank3^+/−^ mice and compared it to WT mice (Figure 6H). Similar to sleep-disrupted WT mice, Shank3^+/−^ mice showed a smaller suppression of serotonin signaling after intruder entry (Figures 6I and 6J). Together, these findings indicate that Shank3^+/−^ mice recapitulate several key features of the sleep disruption-associated circuit state, including LSv hyperactivity, blunted MRN serotonergic dynamics, and attenuated LSv serotonin responses during social challenge.

Finally, we asked whether manipulating either node of this circuit could reduce aggression in Shank3^+/−^ mice. We first used chemogenetics to suppress LSv neurons in Shank3^+/−^ mice (Figure 6K) and found that this manipulation reduced aggressive behavior (Figures 6L and S10C). We then generated a double-transgenic mouse line to target MRN^SERT^ neurons in Shank3^+/−^ mice (Figure 6M). Chemogenetic activation of MRN^SERT^ neurons likewise reduced aggression (Figures 6N and S10D). Thus, despite arising in a distinct genetic context, heightened baseline aggression in Shank3^+/−^ mice remains sensitive to manipulation of the same MRN-LSv circuit implicated in sleep disruption-induced aggression.

## Discussion

Sleep disruption is a public health scourge, impairing everything from cardiovascular function to cognitive performance to emotional regulation^6,67,68^. Across species, one of the most consistent and destructive consequences of sleep disruption is increased irritability and aggression^7–9,69–71^. This relationship is particularly relevant to ASD, in which sleep disturbance and aggressive behavior frequently co-occur^11,12^ and are top priorities for both patients and their caregivers^13–16^. Nevertheless, how disrupted sleep translates into a heightened propensity for aggression has remained unclear.

Here we discovered a serotonergic circuit from the MRN to the LSv that appears to mediate the link between sleep disruption and aggression. Mild, repeated sleep disruption made mice more aggressive, without causing a massive stress response or broad behavioral dysregulation. Human genetics independently highlighted septal and serotonergic cell populations, converging with our mouse circuit analyses. Combining immunohistochemistry, anatomical tracing, pharmacology, electrophysiology, and fiber photometry, we found that sleep disruption increased local inhibitory drive onto MRN^SERT^ neurons, thereby blunting serotonin dynamics and disinhibiting LSv neurons. Manipulating MRN^SERT^ neurons, LSv neurons, or the projection between them was sufficient to reduce aggression after sleep disruption. Finally, Shank3^+/−^ mice recapitulated many of the same circuit dynamics we observed in sleep-disrupted wildtype mice, and circuit-targeted interventions successfully suppressed aggression in this model. Together, our results uncover a neural circuit that is especially vulnerable to sleep disruption and may lower the threshold for aggression in a sleep-disrupted state. It remains to be seen whether the same mechanism underlies other internal states that increase the propensity for aggression, such as hunger or pain.

The LS emerged as a critical node in this sleep-dependent shift in aggression. The LS comprises dorsal, intermediate, and ventral subregions with distinct molecular, anatomical and functional properties^42,72–74^. These subregions’ respective contributions to aggression remain unclear, as most previous studies either manipulated the LS broadly or did not specifically compare the functional roles of different subregions^22,23,75–77^. Here we find that in baseline conditions, LSd and LSv exert opposite effects on aggression, with LSd inhibiting aggression and LSv promoting it. This functional opposition is consistent with previous electrophysiological evidence that LSd neurons provide inhibitory input to LSv neurons^76^, implying that these two regions may exhibit opposite activity patterns. Thus, our results extend classic observations of “septal rage” by suggesting that the LS is not a uniform suppressor of aggression; rather, its behavioral effects depend critically on subregion. Future work should determine both the cell types and differential projections that allow these LS subregions to modulate aggression in contrasting ways^78^.

Furthermore, we find that of the LS subregions, LSv is uniquely susceptible to the effects of sleep disruption: our protocol triggered sustained hyperactivity in the LSv without concurrent changes in LSd. Importantly, this hyperactivity appears to set the stage for the increased aggressive behavior that we observed in sleep-disrupted mice, since inhibiting LSv activity prevented the increase in aggression following sleep disruption. Together with recent evidence that social trauma recruits lateral septal circuitry to reshape subsequent social behavior^79^, our findings support the idea that the LS integrates prior experience and internal state to influence social responses.

Moving one step upstream from LSv, our findings identify MRN serotonergic input as an inhibitory regulator of this LSv-dependent aggression. Serotonin has long been associated with the restraint of aggression^26–28,80^. Our study extends this framework by identifying a crucial downstream target (LSv) and behavioral context (sleep disruption) for serotonin’s anti-aggressive role. Inhibition of MRN^SERT^ neurons under baseline conditions increased aggression, whereas activation of MRN^SERT^ neurons or their axons in the LSv reduced aggression following sleep disruption. Together with our findings that serotonin suppresses LSv neuronal activity and that LSv neural activity rises dramatically during a social challenge, these observations support a model in which MRN serotonergic input normally acts as a brake on LSv-dependent aggression. Furthermore, our findings suggest why the LSv may be more susceptible to sleep disruption than other LS subregions: it receives denser serotonergic innervation.

Interestingly, a recent paper examined dopamine release in the LS (specifically, LSd) during aggressive encounters, and found that the introduction of an intruder mouse led to a prolonged increase in dopamine levels in the LSd^77^. In contrast, our recordings revealed a prolonged decrease in LSv serotonin levels after intruder entry. These contrasting neuromodulatory dynamics may reflect complementary mechanisms for regulating aggression, with dopamine acting to facilitate aggression and serotonin acting to restrain it. More broadly, the modulation of dopaminergic dynamics by prior fighting experience^77^ and serotonergic dynamics by sleep disruption suggests that distinct neuromodulatory inputs to the LS may adjust the propensity for aggression according to an animal’s prior experience and internal state.

Our results further identify a local inhibitory mechanism that may account for the blunted MRN serotonergic activity following sleep disruption. GABAergic and serotonergic populations in the MRN showed opposing temporal activity patterns across the recovery period after sleep disruption. Anatomically, local VGAT-positive boutons closely apposed serotonergic neurons, and bidirectional chemogenetic manipulation of MRN GABAergic neurons produced corresponding changes in serotonergic fos expression. Together, these findings suggest that when animals are sleep disrupted, enhanced local GABAergic inhibition blocks MRN serotonergic neurons from exhibiting their normal increase in activity toward ZT12. Although previous studies have implicated LS serotonin signaling in anxiety- and stress-related behaviors^47,49,81^, this is the first study to reveal how serotonin acts within the LS to regulate aggression. Future work will need to define the serotonin receptors responsible for the behavioral effect and further characterize the subtype of MRN serotonin neurons, including whether they co-release other transmitters and collateralize to other brain regions.

*In vivo* GRAB_5-HT_ recordings showed that social challenge evokes a large and prolonged suppression of serotonin signaling in the LSv, a response that was attenuated by sleep disruption. Thus, disrupted sleep may alter both the dynamic range and baseline state of serotonergic signaling, weakening serotonergic restraint over LSv activity during social challenge. Because intensity-based photometry recordings can only report relative changes in serotonin dynamics, we conducted two experiments to estimate absolute serotonin levels in the LSv. Both of these experiments implied reduced serotonin tone, but with methodological limitations. Future measurements of serotonin turnover and receptor function will be important to further define how disrupted sleep weakens this inhibitory circuit.

To explore the clinical relevance of our circuit, we chose to study Shank3^+/−^ mice. SHANK3 is an ASD-associated gene encoding a postsynaptic density scaffolding protein, and multiple Shank3 mutant models have been developed to study ASD-related behavioral phenotypes^59,60^. Prior work has linked Shank3 dysfunction to altered social behavior, repetitive or self-injurious behaviors, aggression-related phenotypes, and disrupted sleep, although the specific phenotypes vary across alleles, species and housing conditions. For example, Shank3B mutant mice were reported to show impairments in both sociability and aggression, although the animals were singly housed in that study^82^, while they were group-housed here. Heterozygous Shank3^+/−^ mutant macaques exhibit sleep disturbances, including increased wakefulness during the night, as well as elevated self-biting and cage-shaking behaviors^83^. Several Shank3 mutant mouse models have also been reported to show reduced sleep during the inactive phase or impaired sleep regulation^63,84,85^, and correction of adolescent sleep abnormalities was sufficient to improve social deficits in one Shank3 model^85^. Thus, previous studies establish that Shank3 mutations affect sleep and pro-social behavior, but the circuits underlying these behavioral changes remained unclear.

We found that Shank3^+/−^ mice recapitulate several phenotypes observed in WT mice after sleep disruption, including elevated aggression, high NREM delta power, LSv hyperactivity, blunted MRN serotonergic dynamics, and attenuated LSv serotonin responses during social challenge. These parallels raise the possibility that a sleep-sensitive raphe-septal mechanism contributes to baseline aggression in this ASD-relevant mouse line. Consistent with this model, both LSv inhibition and MRN^SERT^ activation reduced aggression in Shank3^+/−^ mice. Future work will be essential to determine whether this sleep-serotonin-septal mechanism generalizes across other ASD models associated with irritability and whether sleep-promoting interventions might normalize behavior by normalizing MRN-LSv dynamics. Indeed, small clinical studies have suggested that treating sleep disruptions can improve externalizing behavior and irritability in some patients with ASD^86^.

Together, our findings suggest that sleep disruption disinhibits a serotonergic circuit that normally constrains aggressive escalation during social encounters. Mechanistically, enhanced local GABAergic regulation of MRN serotonergic neurons weakens serotonergic restraint of the LSv. This persistent change in brain state biases social encounters from affiliative to antagonistic, analogous to how sleep disruption may reduce empathy for others’ pain^87^. The fact that these behavioral changes are conserved across species implies that they may sometimes serve an adaptive purpose, for example to heighten defensive responses in threatening conditions or reduce social interference when sleep need is high. Too often, however, the emotional and behavioral changes triggered by sleep disruption lead to unwelcome outcomes, especially in conditions such as ASD. Uncovering how sleep disruption disturbs brain functioning emphasizes the importance of maintaining healthy sleep habits and highlights sleep-sensitive subcortical circuits as potential targets for understanding and treating maladaptive aggression.

## Materials and Methods

### Animals

Mice were housed in groups of two to five per cage on a 12-hour light/12-hour dark cycle with food and water ad libitum. Male C57BL6/J (strain 000664, the Jackson Laboratory), SERT-Cre (TG[Slc6a4-cre] ET33Gsat; GENSAT Project at Rockefeller University; MGI: 3836639), and VGAT-Cre (strain 028862, the Jackson Laboratory) mice were crossed with female CD1 mice and first-generation CD1 hybrid mice were used for all experiments. Shank3^+/−^ (B6.CG-Shank3tm2.1Bux/J;strain 032169, the Jackson Laboratory) mice were crossed with SERT-cre mice to manipulate serotonergic neurons in Shank3^+/−^ mice. All Shank^+/−^ mice used in these studies were heterozygous for the Shank3 deletion and WT littermates were used as controls. Group-housed adult male BALB/c mice were used as intruders in the resident-intruder test. Male mice were used in this study because the behavioral paradigm was designed to assess territorial aggression, which is robustly expressed by male mice. Female aggression generally arises in distinct behavioral contexts, including during and after pregnancy, and these contexts were not examined in the present study. All procedures complied with the animal care standards set forth by the National Institutes of Health and were approved by Stanford University’s Administrative Panel on Laboratory Animal Care.

### Mild sleep disruption

Mild sleep disruption was performed during the light phase for 3 consecutive days. Mice were kept in their home cages and gently awakened for 3 h each day from ZT2 to ZT5. Sleep was disrupted using the gentle touch method^30–35^, including light cage tapping, movement of bedding, and gentle touch when necessary to prevent the mice from falling asleep. Care was taken to minimize stress and avoid excessive physical stimulation. Mice were allowed to sleep normally outside the ZT2-5 disruption period. Control mice were left undisturbed in their home cages during the corresponding period. Behavioral testing was performed as indicated in the experimental timeline.

### Behaviors

#### Resident-intruder test

For the pre-test, the experimental mouse was allowed to habituate for 3 minutes before an intruder BALBc mouse was introduced to the experimental mouse’s home cage for 3-5 minutes. Resident-intruder interactions were recorded for 3 min in CD1 hybrid-background resident mice and 5 min in C57BL6/J-background resident mice. The pre-test was performed 1 week before the post-test and was used to establish each mouse’s baseline level of aggression. For the post-test, the experimental mouse underwent a resident-intruder interaction of the same duration as the pre-test (3 min for CD1 hybrid-background mice; 5 min for C57BL6/J-background mice). The intruder was then removed for 3 min, after which a second novel BALB/c intruder was introduced for an additional 3–5 min interaction. The second resident-intruder interaction was included to increase the opportunity to observe aggressive behavior. Both control and sleep-disrupted mice went through the exact same procedures, and the experimenters were blinded to group identity. Attack, tail rattling, and investigation were manually scored from the videos, and any duration of attack was sufficient to label a mouse as aggressive for comparisons between aggressive and non-aggressive mice. BALB/c mice were always younger or smaller in size than the test mouse. A novel BALB/c intruder was used for each resident-intruder session for a given test mouse.

#### Three-chamber test

The test mouse was first placed into the center of a three-chamber apparatus (length, 72 cm; width, 23 cm; height, 25 cm) for 3 minutes, during which two empty cups were placed at the corners of the two side chambers. After habituation, an unfamiliar mouse (stranger) was placed under one cup and the other cup was kept empty. The barriers were then raised to allow the test mouse to explore freely for 10 minutes. Between sessions, all cups and the chamber were wiped with 70% ethanol. Time spent in each chamber, velocity, and total distance moved were analyzed through Biobserve Viewer (version 3.0.1.442). Social preference was calculated from the time spent in the social chamber and empty chamber: social preference (%) = [(time in social chamber − time in empty chamber) / (time in social chamber + time in empty chamber)] × 100.

#### Open field test

Mice were placed into a behavioral box (40 x 40 cm) and allowed to explore freely for 10 minutes. After every session, the box was wiped with 70% ethanol. Biobserve Viewer (version 3.0.1.442) was used to analyze center time (%), velocity, and distance travel.

### Surgery and Viruses

Mice were anesthetized with 2% isoflurane and placed in a stereotaxic frame. Viral vectors were injected into the target region using a glass microinjection pipette. The stereotaxic coordinates for each target site were as follows: LSd (AP +0.65 mm, ML ±0.60 mm, DV −2.70 mm), LSv (AP +0.65 mm, ML ±0.60 mm, DV −3.45 mm), DRN (AP −4.50 mm, ML 0 mm, DV −3.20 mm) and MRN (AP −4.10 mm, ML 0 mm, DV −4.50 mm). For LSv injections, 200 nL of virus was infused at 50 nL/min. For MRN injections, 500-700 nL of virus was infused at 100 nL/min. Immediately before infusion, the pipette tip was positioned 0.05 mm below the target coordinate and left in place for 2 min. After infusion, the pipette was left in place for an additional 10-15 min and then slowly withdrawn.

For experiments requiring optical fiber implantation, optical fibers were slowly lowered into the target region and secured to the skull using C&B Metabond and light-cured dental adhesive cement (Geristore A&B paste, DenMat). For photometry recordings, unilateral optical fibers (Doric) with a 400 μm core diameter were implanted above the LSv. For optogenetic experiments, bilateral optical fibers (Doric) with 200 μm core diameters were implanted above the LSv.

The adeno-associated viruses (AAVs) used for stereotaxic injections were AAV_DJ_-hSyn-mCherry, AAV_DJ_-hSyn-hM4D(Gi)-mCherry, AAV_DJ_-hSyn-hM3D(Gq)-mCherry, AAV_retro_-hSyn-mCherry, AAV_DJ_-EF1-DIO-mCherry, AAV_DJ_-EF1a-DIO-hM4D(Gi)-mCherry, AAV_DJ_-EF1a-DIO-hM3D(Gq)-mCherry, AAV_DJ_-EF1-DIO-eYFP, AAV_DJ_-EF1-DIO-hChR2(H134R)-eYFP, AAV_8_-CaMKIIa-jRCaMP1b, and AAV_DJ_-EF1a-DIO-mGFP-T2A-Synaptophysin-mRuby-SV40pA which were purchased from Stanford Gene Vector and Virus Core. AAV_9_-hSyn-5HT3.0 was purchased from WZ Biosciences. AAVs were diluted to a final working titer of approximately 2-5 × 10¹² vg/mL before stereotaxic injection.

### Chemogenetic manipulations

Clozapine-N-oxide (CNO; HelloBio) was administered intraperitoneally 40 min before behavioral testing at 10 mg/kg for inhibition or 3 mg/kg for activation^88,89^. mCherry-expressing control mice were tested with both CNO doses (3 and 10 mg/kg) to provide dose-matched controls for hM3Dq and hM4Di experiments, respectively. In all chemogenetic experiments, mCherry-expressing control mice received the same CNO dose and injection schedule as the corresponding experimental mice. CNO was administered only before the post-test; pre-test aggression was measured without CNO and served as the within-subject baseline. Post-test behavior was compared both with each mouse’s pre-test baseline and between mCherry control and experimental virus groups.

### Optogenetic manipulations

Optogenetic stimulation of ChR2 was delivered through optical fiber implants (Doric) with a 200μm core diameter and 0.66 numerical aperture. Blue light was delivered using a 450nm LED source (Prizmatix) at 20Hz with a 10ms pulse width. Optical fibers were connected to the LED source through an FC/PC adapter and a fiber-optic rotary joint commutator (Doric Lenses), allowing unrestricted movement during behavioral testing. For all optogenetic experiments, control mice received the same light-delivery protocol as experimental mice. Post-test behavior was compared both with each mouse’s pre-test baseline and between control and experimental groups.

### Immunohistochemistry and c-fos analysis

Mice were anesthetized with isoflurane and perfused with chilled 4% paraformaldehyde (PFA) in PBS. Brains were removed, postfixed in 4% PFA for 24 hours, and then in 30% sucrose for 2 days, all under 4°C. Frozen brains were then sectioned coronally at 40 μm on a cryostat (Leica). Brain slices were washed in PBS 3 times, each for 10 minutes, and then incubated in 5% goat serum, 0.03% Triton X-100 for c-fos related experiments and 0.3% Triton X-100 for axon signal amplification, in PBS for 1 hour at room temperature. Then, the slices were incubated in primary antibodies (c-fos 1:1000, TpH 1:500) overnight in 4°C. After 3 PBS washes, each for 10 minutes, the slices were incubated in secondary antibody (all 1:500) for 2 hours at room temperature. All steps were on a shaker. Slices were then washed 3 times in PBS and mounted with Vectashield (H-1200 and H-1000, Vector Laboratories). Imaging was performed on a Nikon A1confocal microscope. Imaging parameters were adjusted to avoid saturation of c-fos fluorescence.

For c-fos quantification in the LS and MRN, three sections spanning the anterior, middle, and posterior portions of each region were analyzed from each mouse. c-fos-positive cells were counted per section and counts from the three sections were averaged to generate a single value for each mouse. Quantification was performed manually by an experimenter blinded to experimental group.

### Axonal density quantification

Axonal density was quantified using ImageJ. For each image, regions of interest were manually drawn around the target subregions, and fluorescence signal was thresholded using identical parameters across sections within each experiment. Axonal density was calculated as the thresholded fluorescent area normalized to the total area of the region of interest. For each mouse, 3-4 coronal sections were analyzed, and values were averaged to generate one value per animal for statistical analysis. For comparisons between LSd and LSv, axonal density was quantified from both subregions within the same sections and analyzed using paired statistics.

### Synaptophysin-based visualization of local MRN GABAergic inputs

MRN sections expressing DIO-mGFP-T2A-Synaptophysin-mRuby were immunostained for TpH and visualized with an Alexa Fluor 647 to label serotonergic neurons. Images were acquired using a Leica SP8 confocal microscope. For three-dimensional visualization of TpH-positive neurons, VGAT-derived processes, and synaptophysin-mRuby puncta, z-stacks were acquired using a 63× objective with 2× digital zoom at 1024 × 1024-pixel resolution. Three-dimensional reconstructions were generated using Imaris software (Oxford instruments).

### Fiber photometry

Implanted optical fibers (400 µm diameter, 0.66 numerical aperture, Doric lenses) were connected to low-autofluorescence patch cords with the same diameter and numerical aperture (Doric). Fluorescence signals were filtered through a fluorescence mini cube (Doric) and collected at a femtowatt photodetector (Newport #2151). LEDs (Doric) emitted frequency-modulated ultraviolet (405 nm), blue (465 nm), and green (560 nm) light to stimulate control, GRAB, and RCaMP signals through the same fiber. Digital signals were sampled at 1.0173 kHz, demodulated, amplified, and recorded by a signal processor (RZ5P, Tucker-Davis Technologies) using Synapse software (Tucker-Davis Technologies). To reduce photobleaching confounds, animals were recorded for an additional 5 min before any baseline or behavioral testing began, so that these minutes could be discarded from subsequent analysis.

MATLAB (MathWorks) scripts from Tucker-Davis Technologies were used to process photometry signals. Signals were down-sampled by a factor of 10 and smoothed (window size = 30 ms) to reduce high-frequency noise. Intruder entry responses were analyzed in 300 s windows around intruder/object entry, with Z-scores calculated based on the mean and standard deviation of the signal for the first 150 s. Attack was analyzed in 20 s windows around attack onset (biting) with Z-scores calculated based on the mean and standard deviation of the signal for the first 5 s. Areas under the curve were calculated using the trapezoidal numerical integration of the Z-scores for windows defined in the figure legends. These analysis windows were chosen based on visual inspection of the traces and applied consistently for any comparisons between traces.

To analyze spontaneous activity in LSv neurons, the baseline signal (2.5 min prior to intruder entry) was downsampled by a factor of 10 and debleached by fitting a double-exponential curve and subtracting the fit from the raw data. We then used the MATLAB function findpeaks to identify local peaks that were at least 1.5 Z scores in prominence and 150 ms in width at half peak, as previously described^90,91^.

### Serotonin sensor quenching

Mice expressing GRAB-5HT in the LSv were allowed to habituate to the recording chamber. After 8 minutes of baseline recording, mice underwent 3 minutes of resident-intruder test and then received RS 23597-190 hydrochloride (20 mg/kg, i.p.; Tocris). Fluorescence was recorded continuously throughout the session, including for 20 minutes after drug administration. Photometry signals were processed by calculating the deltaF/F based on the mean signal in the last 5 min of the baseline recording period. Full-session traces were then visually inspected to determine when they reached a plateau (on average, ∼7 min after drug injection), and the mean deltaF/F was calculated from the time of plateau until the end of the recording. We chose to use deltaF/F rather than Z scores for this analysis to minimize the chance that differences in the variance of the baseline signal would confound our estimates of the effect of drug administration.

### Electrophysiology

Electrophysiological recordings were performed in brain slices from male mice aged 8-16 weeks. Mice were deeply anesthetized with ketamine (75 mg/kg) and dexmetomidine (0.25 mg/kg) for preparation of acute brain slices. Once anesthetized, mice were quickly perfused with ice-cold, carbogenated NMDG-slicing solution containing (Sigma-Aldrich; in mM): 92 N-methyl-D-glucamine (NMDG), 2.5 KCl, 1.25 NaH2PO4, 30 NaHCO3, 20 HEPES, 25 glucose, 2 thiourea, 5 Na-ascorbate, 3 Na-pyruvate, 0.5 CaCl2·2H2O, and 10 MgSO4·7H2O saturated with 95%O2 / 5% CO2 (pH 7.3-7.4; 290-300 mOsm). Following perfusion, brains were dissected and coronal slices (220 um) were prepared using a Leica VT 1200S vibratome in the NMDG-slicing solution. Slices were recovered at 34C for 10 min. in carbogenated NMDG-slicing solution before being transferred to room temperature modified HEPES holding artificial cerebrospinal fluid (aCSF) containing (Sigma-Aldrich; in mM): 92 NaCl, 2.5 KCl, 1.25 NaH2PO4, 30 NaHCO3, 20 HEPES, 25 glucose, 2 thiourea, 5 Na-ascorbate, 3 Na-pyruvate, 2 CaCl2·2H2O, and 10 MgSO4·7H2O saturated with 95% O2 / 5% CO2 (pH 7.3-7.4; 290-300 mOsm). Slices were recovered at room temperature the HEPES holding aCSF for a minimum of 1 hour before being transferred to the recording chamber. All acute brain slices were prepared starting at ZT 12, and all solutions were prepared fresh weekly.

Coronal brain slices were continuously perfused at a rate of 1.5-2 mL/min with carbogenated aCSF containing (Sigma-Aldrich; in mM): 126 NaCl, 21.4 NaHCO3, 2.5 KCl, 1.2 Na H2PO4, 2.4 CaCl2·2H2O, 1.2 MgSO4·7H2O, and 11.1 glucose, saturated with 95% O2 / 5% CO2 (pH 7.4; 290-300 mOsm), and maintained at 29-31°C in a recording chamber within an upright microscope (Nikon Eclipse FN1). Patch pipettes (2-5 MΩ) were pulled (P-97; Sutter Instruments) from single-filament borosilicate glass capillaries (1.5 mm OD, 1.1 mm ID; Sutter Instruments) were filled with an internal solution containing (Sigma-Aldrich; in mM): 117 K-gluconate, 2.8 NaCl, 5 MgCl2·7H2O, 0.2 CaCl2·2H2O, 2 Na2-ATP, 0.3 Na-GTP, 0.6 EGTA, and 10 HEPES (pH 7.25-7.28; 265-280 mOsm). Whole-cell patch clamp recordings were performed on visually identified neurons within the ventral lateral septum. Signals were amplified (Model 2400 Patch Clamp Amplifier; AM Systems), digitized (Digidata 1440A; Molecular Devices), low-pass filtered at 2 kHz, and sampled at 10 kHz (pClamp 10.6 software; Molecular Devices). Evoked firing rate was assessed using 500 ms current steps ranging from −50 to 500 pA, in 50 pA increments.

Drugs were made up as stock solutions and diluted to appropriate concentrations in aCSF. Stock solution of serotonin (Sigma-Aldrich; 50 mM) was prepared weekly in milliQ H2O. Stock serotonin was then added to aCSF for a final concentration of 25 µM. Serotonin-containing aCSF was continuously carbogenated and perfused over the slice in the recording chamber for 10 minutes before evoked firing rates were assessed. After serotonin-containing aCSF was perfused over the recording slice and evoked firing rates were assessed, the slice was discarded, chamber was cleared with control aCSF before the next slice was added to the chamber for the next set of recordings.

Analysis was done in Python using standard libraries and modules (NumPy, SciPy, Matplotlib, pyABF). To compute evoked firing rates, for each current step, action potentials were detected using the scipy.signal.find_peaks function with 0 mV as the detection threshold. Action potential detection was restricted to the 500 ms during which the current step was applied. The firing rate was then computed by dividing the number of detected action potentials by the 500 ms duration detection window.

### Corticosterone ELISA

Mice were euthanized by rapid decapitation, and trunk blood was collected immediately for serum corticosterone analysis. All groups were sampled at ZT6. To minimize additional disturbance before blood collection, only one mouse per cage was used for sampling, and decapitation was performed within 30 s of initial cage disturbance. Sleep-disrupted mice were sampled at ZT6, 1 h after completion of the 3-h sleep disruption paradigm (ZT2-ZT5) on day 3. For the foot-shock positive control group, mice received 10 foot shocks (0.75 mA, one shock per min), and blood was collected at ZT6, 1 h after the end of foot-shock exposure, matching the interval between the end of sleep disruption and blood collection.

Blood samples were allowed to clot at room temperature for 20 - 30 min and were then centrifuged at 1,800 × g for 20 min at room temperature. The clear serum fraction was carefully transferred to low-bind tubes kept on ice and stored at −80°C until analysis. Serum corticosterone levels were measured using a commercially available ELISA kit (Arbor Assays). Samples were diluted and assays performed according to the manufacturer’s instructions. All of the samples were assayed in duplicate along with our in-house quality control pools.

### EEG/EMG surgery

EEG/EMG surgeries were performed at 8-12 weeks of age. The mice were anesthetized with isoflurane (induction 4%; 4L/min O2, maintenance 1.5-2.5; 2L/min O2) and received a subcutaneous injection of Buprenorphine Slow Release (0.5 mg/kg) before being placed in the stereotaxic rig (David Kopf Instruments, Tujunga, CA) on a heating pad. Antibiotic ointments were applied, and 0.3 mL of saline was injected subcutaneously to prevent dehydration. The headsets consist of stainless steel mini-screws (US Micro Screw) and metal wires (316SS/44T) and were implanted on the skull above the frontal (AP + 1.5 mm; ML 1.5 mm) and temporal (AP - 2 mm; ML 2 mm) lobes. The metal wires were placed intramuscularly bilaterally in the nuchal muscles for EMG. The EEG/EMG headset was mounted on the skull with Metabond (Parkell) and Fusion Flo (Prevest DenPro). After surgery, the mice were placed in a separate cage on a heating pad for recovery and subsequently housed with littermates.

### EEG/EMG recordings and analyses

Two weeks after surgery, the mice were habituated in the EEG/EMG recording cages for 3 days before recording commenced. During habituation and EEG/EMG recording, mice were single-housed to prevent entanglement of the tethered recording cables between cagemates. To test how the repeated mild sleep disruption paradigm affected sleep, we recorded EEG/EMG signals for 96 hours, including 1 day of baseline and 3 days of sleep disruption. To test baseline sleep differences in Shank3^+/-^ mice, we recorded EEG/EMG signals for 24 hours. EEG/EMG signals were amplified using a multi-channel amplifier (Grass Instruments) and recorded with VitalRecorder (Kissei Comtec Co.) at a sampling rate of 256 Hz. Raw EEG/EMG data were converted to SleepSign (Kissei Comtec Co.), exported to MATLAB (MathWorks, Natick, MA, USA), digitally band-pass filtered (EEG: 1-126 Hz; EMG: 10-40 Hz) using a second-order Butterworth filter, and underwent zero-phase filtering with forward and reverse application of the filter coefficients. Sleep recordings were scored using AccuSleep^92^. A minimum of 1 hour was scored manually in 4-second epochs (including wake, NREM, and REM sleep) according to standard criteria. These data were used as labeled input to train the AccuSleep model for state classification. The remainder of the recording was scored automatically and manually checked to ensure appropriate scoring.

### Microdialysis

For in vivo microdialysis, a guide cannula (Amuza) was implanted above the lateral septum at AP +0.65 mm, ML −0.60 mm, and DV −2.70 mm relative to bregma. Microdialysis probes (CX-I-04-01, Amuza) contained a 1-mm semipermeable membrane extending beyond the guide cannula, with the probe tip positioned at approximately DV −3.70 mm and the membrane spanning the lateral septum, including the LSv. A week later, mice were briefly anesthetized with isoflurane before attaching them to a microdialysis probe (CX-I-04-01 Amuza) perfused with artificial CSF solution (147 mM NaCl, 2.82 mM KCl, 1.2 mM CaCl2*2H2O, 1.2 mM MgCl2*6H2O in ultrapure water) at a flow rate of 1 μL/min. The dialysate of the extracellular fluid in the brain tissue was collected in 20-minute fractions (into wells prefilled with 5 μL of 100 mM phosphate buffer with 0.1 mM EDTA-2Na, pH 3.5, to prevent oxidation of monoamines). Mice were able to move freely during microdialysis sample collection, which started more than one hour after attaching them to the system to allow for acclimatization and stabilization under the same light cycle conditions as their holding room. Samples were kept at 4°C during collection until analysis. Mice with visible blood contamination in the microdialysis probe were excluded from analysis. Additionally, probe placement was verified histologically after completion of the experiment, and only mice with probe membranes spanning the intended lateral septal region were included in the analysis.

### HPLC

5-HT concentration in the microdialysate was analyzed using an HTEC-510 HPLC system (Amuza) with an EICOMPAK CAX (2.0 id x 200 mm) separation column operated at a temperature of 35°C with a flow rate of 250 μL/min of the mobile phase (70% 0.1 M ammonium acetate buffer, pH 6.0, including 50 mg/l EDTA-2Na and 50 mM sodium sulfate, 30% methanol). 5-HT was detected using an electrochemical detector with a graphite electrode. Limit of detection for 5-HT in this assay is 0.1 pg/injection. 5-HT concentrations were determined using a 4-point calibration curve in the DataApex Clarity Chromatography Software Version 7.4. 5-HT concentrations in the first two 20-minute collection fractions after stabilization were averaged.

### Cell-type association analysis

We analyzed published GWAS summary statistics for sleep duration^38^ using the MAGMA-based cell-type association framework described previously^37^. Briefly, MAGMA was first used to calculate gene-level associations from the GWAS. For each of the 461 transcriptomic cell types defined in the adult human brain single-nucleus RNA-sequencing atlas^39^, MAGMA gene-property analysis then tested whether genes that were preferentially expressed in that cell type were more strongly associated with sleep duration. Gene-property tests were one-sided in the positive direction, and statistical significance was defined using Bonferroni correction (P < 0.05/461). For the present analysis, we used an updated expression-specificity matrix, in which UMI counts were normalized to counts per million before ln(1 + CPM) transformation and Ensembl-to-Entrez mapping was performed using EnsDb v101.

### Conditional analysis

To identify relatively independent associations among all Bonferroni-significant cell types, we conducted pairwise conditional analyses in MAGMA using their gene-expression specificity profiles as gene covariates. We then applied forward stepwise selection, following the previously described procedure^37^, to define a subset of relatively independent cell-type associations.

### Anatomical overrepresentation

Anatomical overrepresentation for each brain cell type was assessed using the atlas dissection labels to account for differences in sampling across brain regions. Nuclei counts were first summed across donors. For each cell type and dissection, we calculated the ratio of the proportion of that cell type’s nuclei originating from the dissection to the proportion of all atlas nuclei originating from the same dissection. The dissection with the highest observed-to-expected ratio was considered the most overrepresented dissection.

### Serotonergic characterization of cell type 396

Cell type 396 was not annotated as serotonergic in the atlas, whereas the adjacent atlas cluster, cell type 397, was annotated as SER VGLUT3, which motivated further examination of the gene-expression profile of cell type 396. Expression-specificity values for the serotonergic genes FEV, TPH2, SLC6A4, and DDC were extracted from the specificity matrix across all 461 cell types. For each gene, all 461 cell types were ranked by expression specificity, with rank 1 indicating the highest specificity.

### Statistics

For experiments involving multiple groups, subjects were randomly assigned to experimental conditions. Investigators were blinded to group identities during behavioral testing, recordings and data analysis. Quantifications were graphed and analyzed using GraphPad, and all statistical tests were two-sided unless otherwise indicated. Normality was assessed using the Shapiro–Wilk test. Normally distributed data were analyzed using paired or unpaired two-tailed t-tests, one-way repeated-measures ANOVA, or two-way ANOVA, including repeated-measures ANOVA where appropriate. Non-normally distributed data were analyzed using the Mann–Whitney test for unpaired comparisons, the Wilcoxon matched-pairs signed-rank test for paired comparisons, the Friedman test for repeated-measures comparisons involving three or more conditions, or the Kruskal–Wallis test for comparisons among three or more independent groups. Multiple comparisons following ANOVA were performed using Holm–Šídák, Šídák, or Tukey multiple-comparisons tests, as appropriate. Multiple comparisons following Friedman or Kruskal–Wallis tests were performed using Dunn’s multiple-comparisons test. Associations between variables were assessed using Spearman correlation. The specific statistical test used for each experiment is indicated in the corresponding figure legend. No statistical methods were used to predetermine sample size. ns, not significant. \**P* < 0.05, \*\**P* < 0.01, \*\*\**P* < 0.001, \*\*\*\**P* < 0.0001. In all figures, data are shown as mean +/- s.e.m.

## Acknowledgments

We thank William Giardino for helpful discussions; Robert Malenka, Mehrdad Shamloo, and Thomas Sudhof for sharing laboratory equipment; Boris Heifets and AJ Palmer for technical assistance with EEG/EMG surgery; the Stanford Diagnostic Lab for assistance with corticosterone experiments; the Stanford Gene Vector and Virus core for reagents; Martin Krzywinski for assistance with data visualization; and the Stanford Research Computing Center for providing computational resources and support that contributed to these research results. Some of the computing for this project was performed on the Sherlock cluster. J.E.C. was supported by the Phil and Penny Knight Initiative for Brain Resilience at the Wu Tsai Neurosciences Institute, the Stanford School of Medicine Dean’s Fellowship, and the Basic Science Research Program through the National Research Foundation of Korea funded by the Ministry of Education (RS-2024-00409480). L.d.L. was supported by NIH grants MH12814005 and AG082202. H.S-G was supported by the Stanford Maternal and Child Health Research Institute. L.D. was supported by the Uytengsu-Hamilton 22q11 Neuropsychiatry Award from the Stanford Maternal and Child Health Research Institute, the Biology of Trauma Initiative (BTI) Gift from the Broad Institute of MIT and Harvard, and by National Institute of Mental Health (NIMH) grants (R01 MH123486 and R21 MH125358). N.E. was supported by NIH grant MH138645, a Brain & Behavior Research Foundation Young Investigator Grant, a Burroughs Wellcome Fund Career Award for Medical Scientists, a One Mind Rising Star Award, a Simons Foundation Bridge to Independence Award, and a grant from Aligning Research to Impact Autism.

## Author contributions

J.E.C. and N.E. conceived the study and designed the experiments. J.E.C., M.W., and T.H. performed behavior, fiber photometry, and immunohistochemistry experiments. J.E.C., C.E.J., Y.C. and O.G. performed EEG/EMG experiments with key resources and advice from L.d.L. J.E.C., B.K. and J.S.L. performed microdialysis experiments. C.E.L. and O.G. performed slice electrophysiology experiments. H.S-G and L.D performed GWAS analysis. J.E.C. and N.E. visualized the data and designed the figures. The manuscript was written by J.E.C. and N.E. and edited by all authors. N.E. supervised all aspects of the study.

## Data availability

The datasets generated and analyzed in this study are available from the corresponding author upon reasonable request.

## Code availability

Code used for data processing and analysis is available from the corresponding author upon reasonable request.

## Correspondence

Correspondence and requests for materials should be addressed to Neir Eshel.

---

**Figure S1.**
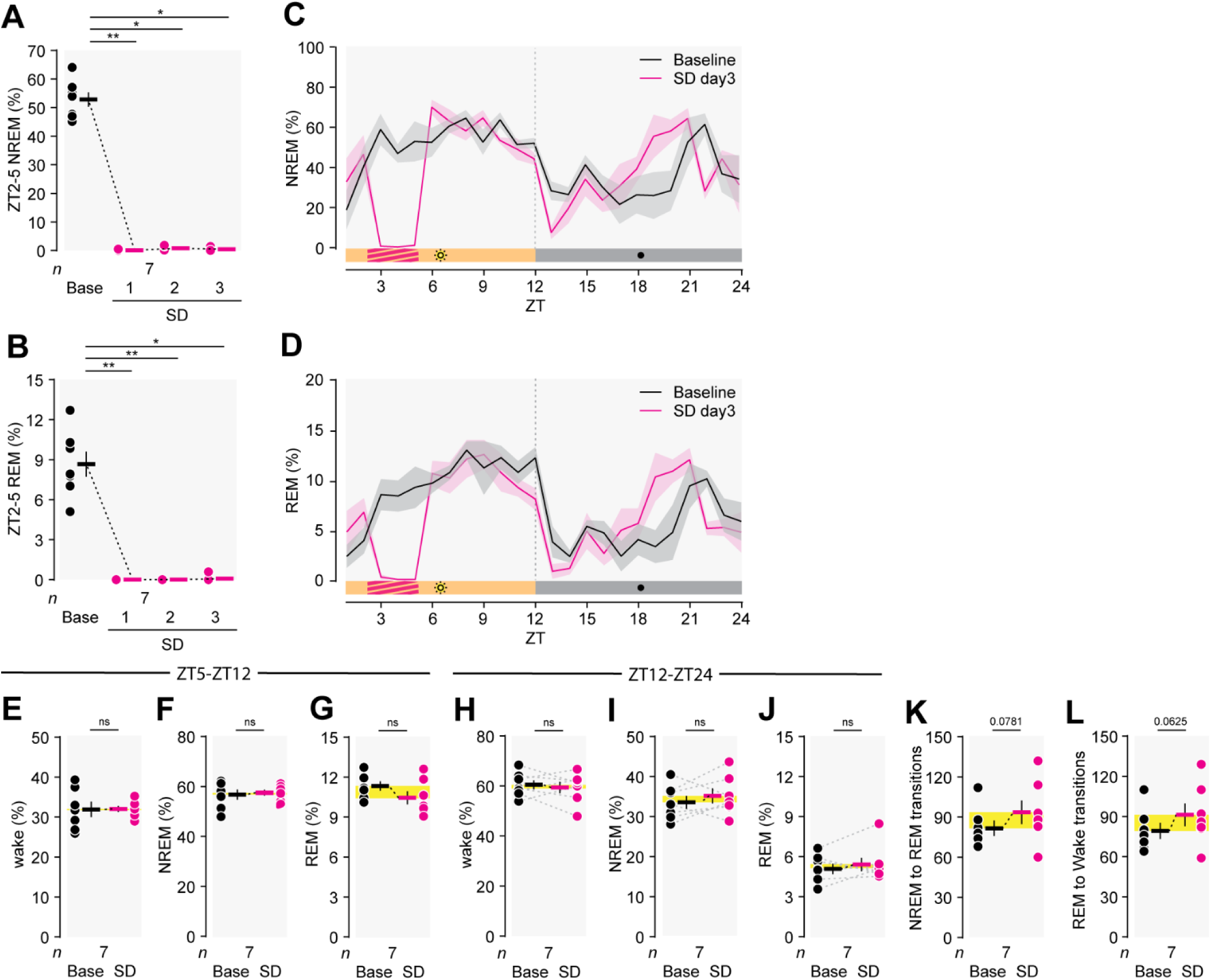
Effects of mild repeated sleep disruption on sleep architecture. (A) Percentage of time spent in NREM sleep during ZT2–5 on the baseline day and across three days of sleep disruption. Friedman test, Friedman statistic = 14.64, *P* = 0.0022. Dunn’s multiple-comparisons test: baseline versus SD1, *P* = 0.0013; baseline versus SD2, *P* = 0.0389; baseline versus SD3, *P* = 0.0214. (B) Percentage of time spent in REM sleep during ZT2–5 on the baseline day and across three days of sleep disruption. Friedman test, Friedman statistic = 19.80, *P* = 0.0002. Dunn’s multiple-comparisons test: baseline versus SD1, *P* = 0.0081; baseline versus SD2, *P* = 0.0081; baseline versus SD3, *P* = 0.0214. (C) Percentage of time spent in NREM sleep over 24 h at baseline and on SD. (D) Percentage of time spent in REM sleep over 24 h at baseline and on SD. (E) Percentage of time spent awake during ZT5–12 at baseline and on SD. Two-tailed Wilcoxon matched-pairs signed-rank test, W = −2.0, *P* = 0.9375. (F) Percentage of time spent in NREM sleep during ZT5–12 at baseline and on SD. Two-tailed Wilcoxon matched-pairs signed-rank test, W = 8.0, *P* = 0.5781. (G) Percentage of time spent in REM sleep during ZT5–12 at baseline and on SD. Two-tailed Wilcoxon matched-pairs signed-rank test, W = −18.0, *P* = 0.1562. (H) Percentage of time spent awake during ZT12–24 at baseline and on SD. Two-tailed Wilcoxon matched-pairs signed-rank test, W = −4, *P* = 0.8125. (I) Percentage of time spent in NREM during ZT12–24 at baseline and on SD. Two-tailed Wilcoxon matched-pairs signed-rank test, W = 10, *P* = 0.4688. (J) Percentage of time spent in REM during ZT12–24 at baseline and on SD. Two-tailed Wilcoxon matched-pairs signed-rank test, W = 10, *P* = 0.4688. (K) Number of NREM-to-REM transitions at baseline and on SD. Two-tailed Wilcoxon matched-pairs signed-rank test, W = 22.0, *P* = 0.0781. (L) Number of REM to wake transitions at baseline and on SD. Two-tailed Wilcoxon matched-pairs signed-rank test, W = 23.0, *P* = 0.0625. SD refers to day 3 of sleep disruption unless otherwise indicated.

**Figure S2.**
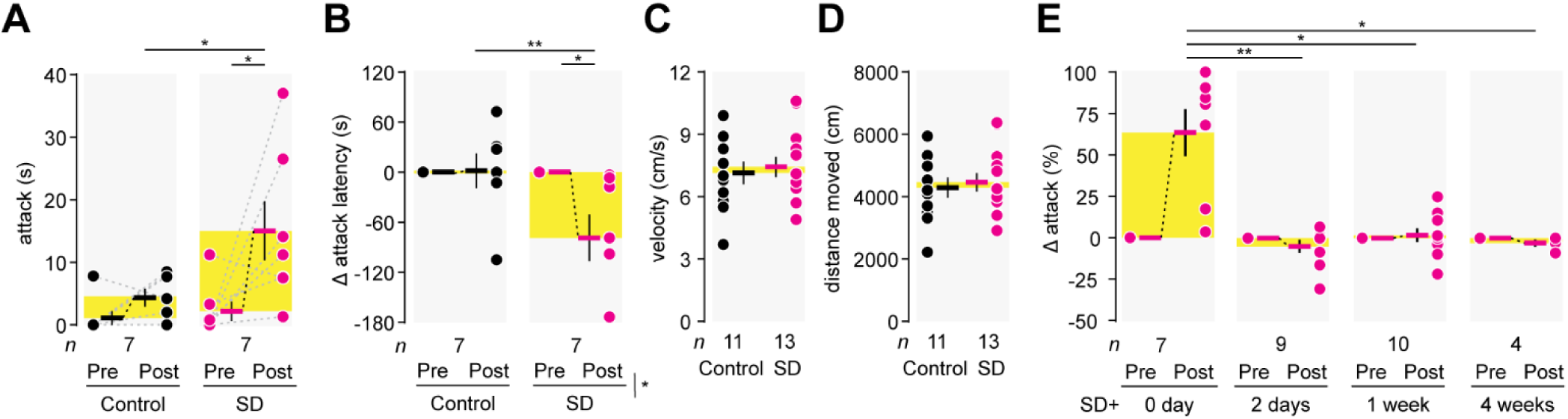
Behavioral effects and persistence of mild sleep disruption-induced aggression. (A) Total attack duration in control and sleep-disrupted mice. Two-way repeated-measures ANOVA: SD × Pre/Post interaction, F_1,12_ = 2.779, *P* = 0.1214; SD, F_1,12_ = 6.144, *P* = 0.0290; Pre/Post, F_1,12_ = 7.765, *P* = 0.0164. Šídák’s multiple-comparisons test: control pre- vs post-test, *P* = 0.6908; sleep-disrupted pre- vs post-test, *P* = 0.0167; control vs sleep-disrupted at pre-test, *P* = 0.9501; control vs sleep-disrupted at post-test, *P* = 0.0171. (B) Change in latency to first attack from pre-test to post-test in control and sleep-disrupted mice. Two-way repeated-measures ANOVA: Pre/Post × Group interaction, F_1,12_ = 5.347, *P* = 0.0393; Pre/Post, F_1,12_ = 4.839, *P* = 0.0481; Group, F_1,12_ = 5.347, *P* = 0.0393. Šídák’s multiple-comparisons test: post-test control vs. sleep-disrupted, *P* = 0.0065; sleep-disrupted pre- vs. post-test, *P* = 0.0155; all other comparisons ns. (C) Velocity during the open field test in control and sleep-disrupted mice. Two-tailed Mann–Whitney test, U = 69, *P* = 0.8981. (D) Distance traveled during the open field test in control and sleep-disrupted mice. Two-tailed Mann–Whitney test, U = 68, *P* = 0.8646. (E) Change in attack percentage on the day of sleep disruption and at 2 days, 1 week, and 4 weeks after sleep disruption. Kruskal–Wallis test, Kruskal–Wallis statistic = 14.69, *P* = 0.0021. Dunn’s multiple-comparisons test: 0 day versus 2 days, *P* = 0.0055; 0 day versus 1 week, *P* = 0.0212; 0 day versus 4 weeks, *P* = 0.0128; all other comparisons ns. SD refers to day 3 of sleep disruption unless otherwise indicated.

**Figure S3.**
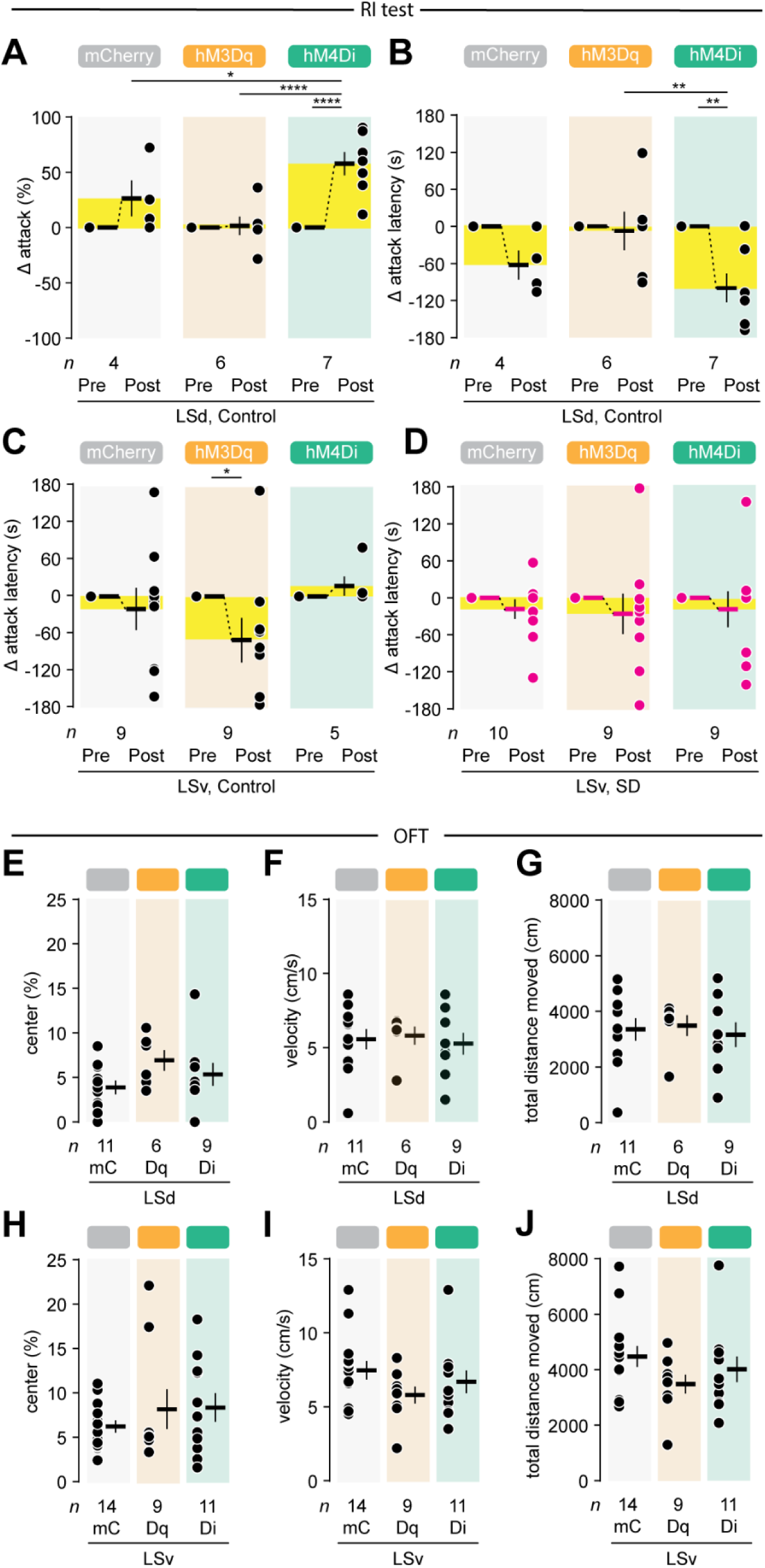
Behavioral effects of LSd and LSv chemogenetic manipulations. (A) Change in attack percentage in control mice expressing mCherry, hM3Dq, or hM4Di in the LSd. Two-way repeated-measures ANOVA, Pre/Post × Group interaction, F_2,14_ = 7.331, *P* = 0.0066; Pre/Post, F_1,14_ = 18.73, *P* = 0.0007; Group, F_2,14_ = 7.331, *P* = 0.0066. Tukey’s multiple-comparisons test: mCherry pre-test versus post-test, *P* = 0.0663; hM3Dq pre-test versus post-test, *P* = 0.8846; hM4Di pre-test versus post-test, *P* < 0.0001; pre-test mCherry versus hM3Dq, *P* > 0.9999; mCherry versus hM4Di, *P* > 0.9999; hM3Dq versus hM4Di, *P* > 0.9999; post-test mCherry versus hM3Dq, *P* = 0.1192; mCherry versus hM4Di, *P* = 0.0321; hM3Dq versus hM4Di, *P* < 0.0001. (B) Change in attack latency in control mice expressing mCherry, hM3Dq, or hM4Di in the LSd. Two-way repeated-measures ANOVA, Pre/Post × Group interaction, F_2,14_ = 3.328, *P* = 0.0657; Pre/Post, F_1,14_ = 12.28, *P* = 0.0035; Group, F_2,14_ = 3.328, *P* = 0.0657. Tukey’s multiple-comparisons test: mCherry pre-test versus post-test, *P* = 0.0732; hM3Dq pre-test versus post-test, *P* = 0.7918; hM4Di pre-test versus post-test, *P* = 0.0011; pre-test mCherry versus hM3Dq, *P* > 0.9999; mCherry versus hM4Di, *P* > 0.9999; hM3Dq versus hM4Di, *P* > 0.9999; post-test mCherry versus hM3Dq, *P* = 0.1628; mCherry versus hM4Di, *P* = 0.4094; hM3Dq versus hM4Di, *P* = 0.0030. (C) Change in attack latency in control mice expressing mCherry, hM3Dq, or hM4Di in the LSv. Two-way repeated-measures ANOVA, Pre/Post × Group interaction, F_2,20_ = 1.462, *P* = 0.2555; Pre/Post, F_1,20_ = 1.415, *P* = 0.2482; Group, F_2,20_ = 1.462, *P* = 0.2555. Tukey’s multiple-comparisons test: mCherry pre-test versus post-test, *P* = 0.5328; hM3Dq pre-test versus post-test, *P* = 0.0383; hM4Di pre-test versus post-test, *P* = 0.6947; pre-test mCherry versus hM3Dq, *P* > 0.9999; mCherry versus hM4Di, *P* > 0.9999; hM3Dq versus hM4Di, *P* > 0.9999; post-test mCherry versus hM3Dq, *P* = 0.2646; mCherry versus hM4Di, *P* = 0.5886; hM3Dq versus hM4Di, *P* = 0.0636. (D) Change in attack latency in sleep-disrupted mice expressing mCherry, hM3Dq, or hM4Di in the LSv. Two-way repeated-measures ANOVA, Pre/Post × Group interaction, F_2,25_ = 0.02807, *P* = 0.9724; Pre/Post, F_1,25_ = 1.912, *P* = 0.1789; Group, F_2,25_ = 0.02807, *P* = 0.9724. Tukey’s multiple-comparisons test: pre-test mCherry versus hM3Dq, *P* > 0.9999; mCherry versus hM4Di, *P* > 0.9999; hM3Dq versus hM4Di, *P* > 0.9999; post-test mCherry versus hM3Dq, *P* = 0.9511; mCherry versus hM4Di, *P* = 0.9999; hM3Dq versus hM4Di, *P* = 0.9578; mCherry pre-test versus post-test, *P* = 0.4787; hM3Dq pre-test versus post-test, *P* = 0.3383; hM4Di pre-test versus post-test, *P* = 0.4926. SD refers to day 3 of sleep disruption unless otherwise indicated. For the resident-intruder test, CNO was administered only before the post-test; the pre-test was performed without CNO and served as the baseline condition. (E-G) Open field center time (E), velocity (F), and total distance traveled (G) in control mice expressing mCherry, hM3Dq, or hM4Di in the LSd. For (E) Kruskal–Wallis test, H = 3.444, *P* = 0.1788; Dunn’s multiple-comparisons test, all comparisons ns. For (F) Kruskal–Wallis test, H = 0.4529, *P* = 0.7974; Dunn’s multiple-comparisons test, all comparisons ns. For (G) Kruskal–Wallis test, H = 0.3548, *P* = 0.8375; Dunn’s multiple-comparisons test, all comparisons ns. (H-J) Open field center time (H), velocity (I), and total distance traveled (J) in control mice expressing mCherry, hM3Dq, or hM4Di in the LSv. For (H) Kruskal–Wallis test, H = 0.5342, *P* = 0.7656; Dunn’s multiple-comparisons test, all comparisons ns. For (I) Kruskal–Wallis test, H = 2.903, *P* = 0.2342; Dunn’s multiple-comparisons test, all comparisons ns. For (J) Kruskal–Wallis test, H = 2.785, *P* = 0.2484; Dunn’s multiple-comparisons test, all comparisons ns.

**Figure S4.**
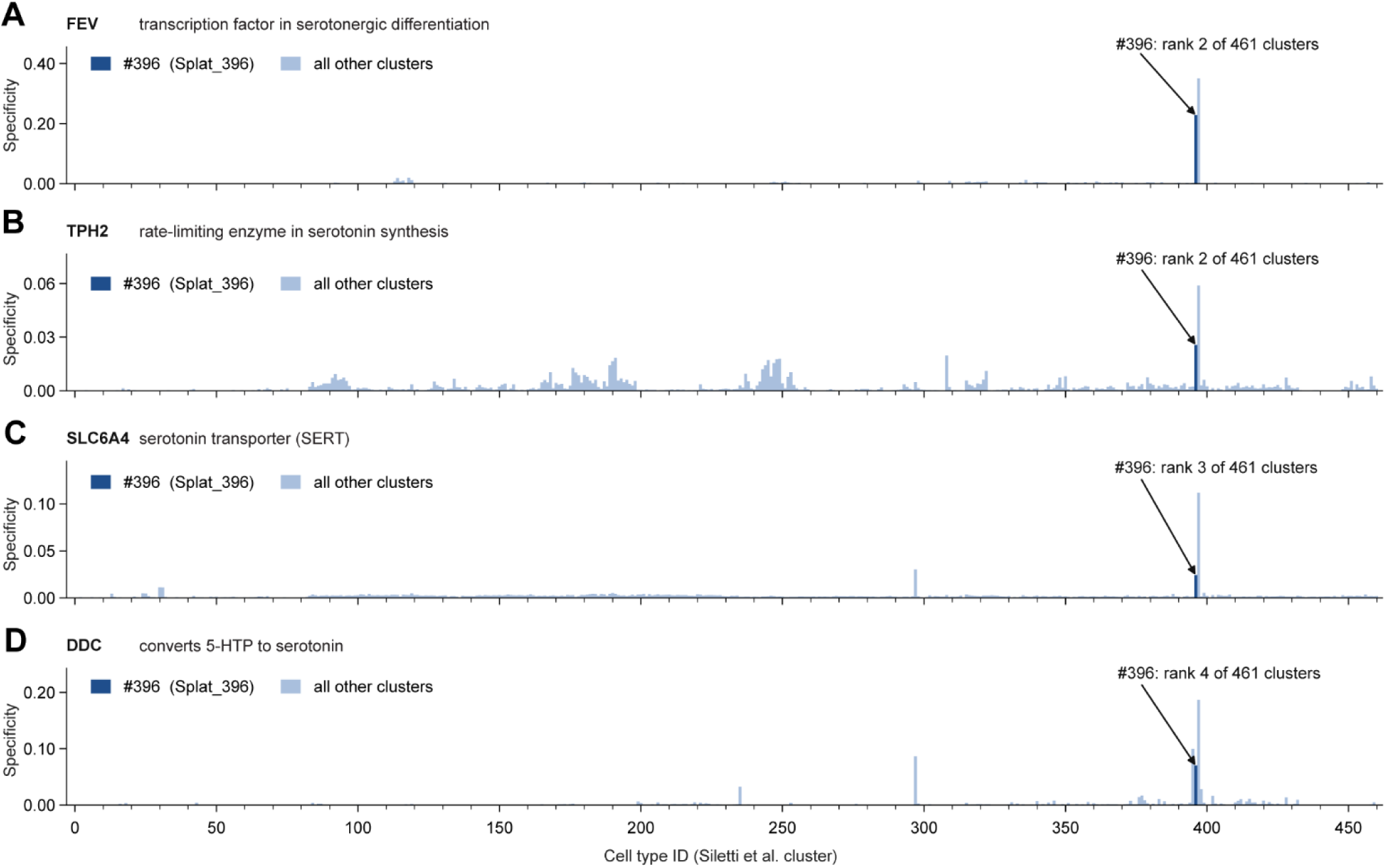
Serotonergic gene-expression specificity of cell type 396. (A-D) Expression specificity of *FEV*, *TPH2*, *SLC6A4*, and *DDC* across the 461 adult human brain cell types. Cell type 396 is highlighted in dark blue. Among all 461 cell types, cell type 396 ranked 2nd for *FEV* and *TPH2*, 3rd for *SLC6A4*, and 4th for *DDC*, with rank 1 indicating the highest expression specificity.

**Figure S5.**
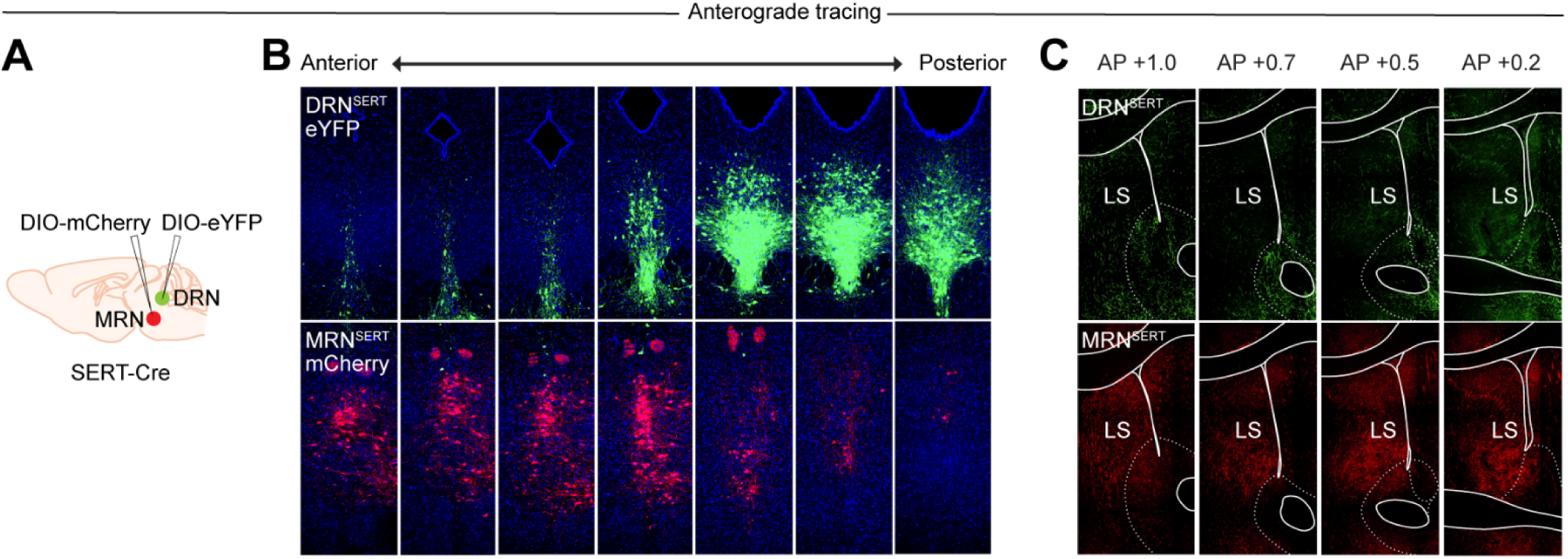
Anatomical organization of serotonergic projections from MRN and DRN to LS. (A) Schematic of Cre-dependent viral labeling of DRN and MRN serotonergic neurons in SERT-Cre mice. (B) Distribution of eYFP-expressing DRN^SERT^ neurons and mCherry-expressing MRN^SERT^ neurons across the anterior-posterior axis of the raphe nuclei. (C) Axonal projections from DRN^SERT^-eYFP and MRN^SERT^-mCherry neurons in the lateral septum across the anterior-posterior axis.

**Figure S6.**
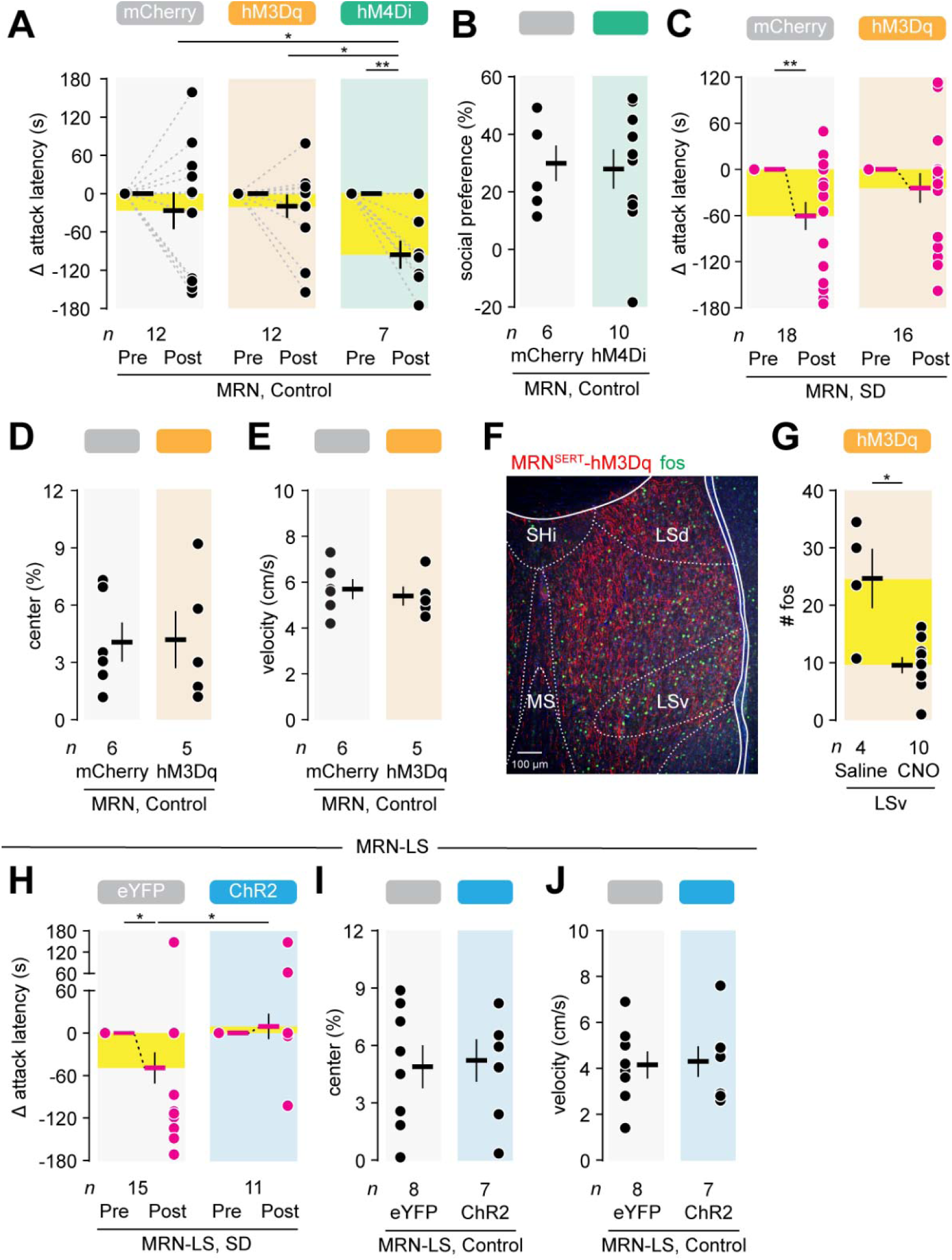
Behavioral and LSv activity effects of MRN serotonergic circuit manipulations. (A) Change in attack latency in control mice expressing mCherry or hM4Di in MRN^SERT^ neurons. Two-way repeated-measures ANOVA: Virus × Pre/Post interaction, F_1,17_ = 2.757, *P* = 0.1152; Virus, F_1,17_ = 2.757, *P* = 0.1152; Pre/Post, F_1,17_ = 8.615, *P* = 0.0092. Šídák’s multiple-comparisons test: mCherry pre- vs. post-test, *P* = 0.5217; hM4Di pre- vs. post-test, *P* = 0.0202; pre-test mCherry vs. hM4Di, *P* > 0.9999; post-test mCherry vs. hM4Di, *P* = 0.0490. (B) Social preference in control mice expressing mCherry or hM4Di in MRN^SERT^ neurons. Two-tailed unpaired t-test with Welch’s correction, t = 0.2152, df = 13.49, *P* = 0.8328. (C) Change in attack latency in sleep-disrupted mice expressing mCherry or hM3Dq in MRN^SERT^ neurons. Two-way repeated-measures ANOVA: Virus × Pre/Post interaction, F_1,32_ = 1.896, *P* = 0.1781; Virus, F_1,32_ = 1.896, *P* = 0.1781; Pre/Post, F_1,32_ = 10.25, *P* = 0.0031. Šídák’s multiple-comparisons test: mCherry pre- vs. post-test, *P* = 0.0043; hM3Dq pre- vs. post-test, *P* = 0.3902; pre-test mCherry vs. hM3Dq, *P* > 0.9999; post-test mCherry vs. hM3Dq, *P* = 0.1087. (D) Percentage of time spent in the center during the open field test in control mice expressing mCherry or hM3Dq in MRN^SERT^ neurons. Two-tailed Mann–Whitney test, U = 14, *P* = 0.9307. (E) Velocity during the open field test in control mice expressing mCherry or hM3Dq in MRN^SERT^ neurons. Two-tailed Mann–Whitney test, U = 11, *P* = 0.5368. (F) Representative image of hM3Dq-expressing MRNSERT axons in the lateral septum and fos expression. Scale bar, 100 μm. (G) Number of fos-positive cells in the LSv of saline- or CNO-treated mice expressing hM3Dq in MRN serotonergic neurons. Two-tailed Mann–Whitney test, U = 4, *P* = 0.0240. (H) Change in attack latency in sleep-disrupted mice expressing eYFP or ChR2 in MRN^SERT^ neurons, with optic fibers positioned above the LSv. Change in attack latency in sleep-disrupted mice expressing eYFP or ChR2 in MRNSERT neurons, with optic fibers positioned above the LSv. Two-way repeated-measures ANOVA: Pre/Post × Group interaction, F_1,24_ = 3.797, *P* = 0.0631; Pre/Post, F_1,24_ = 1.750, *P* = 0.1983; Group, F_1,24_ = 3.797, *P* = 0.0631. Šídák’s multiple-comparisons test: pre-test eYFP vs. ChR2, *P* > 0.9999; post-test eYFP vs. ChR2, *P* = 0.0164; eYFP pre- vs. post-test, *P* = 0.0377; ChR2 pre- vs. post-test, *P* = 0.9003. (I) Percentage of time spent in the center during the open field test in control mice expressing eYFP or ChR2 in MRN^SERT^ neurons, with optic fibers positioned above the LSv. Two-tailed Mann–Whitney test, U = 26.5, *P* = 0.8929. (J) Velocity during the open field test in control mice expressing eYFP or ChR2 in MRN^SERT^ neurons, with optic fibers positioned above the LSv. Two-tailed Mann–Whitney test, U = 27.5, *P* = 0.9807. SD refers to day 3 of sleep disruption unless otherwise indicated.

**Figure S7.**
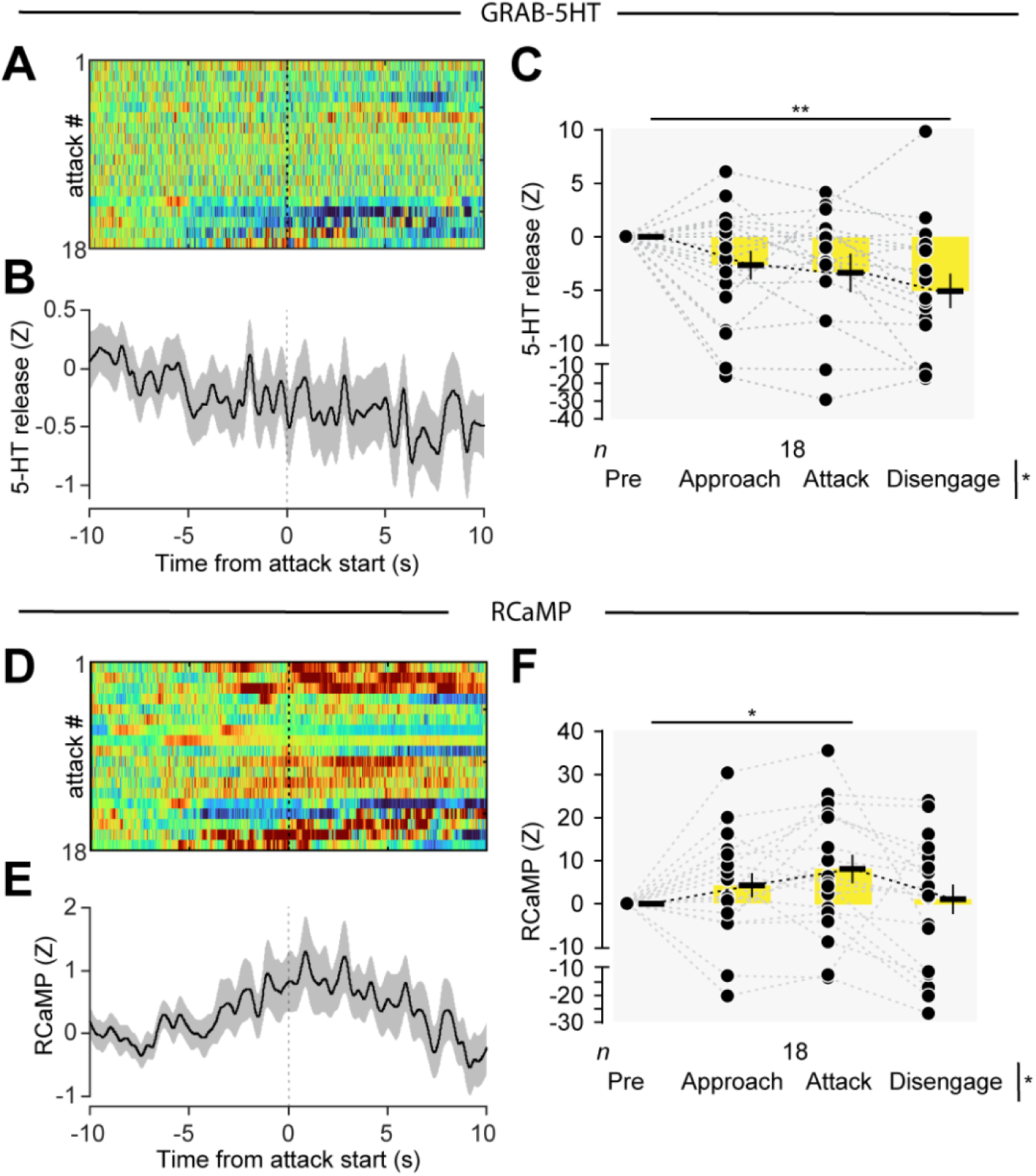
Attack-related serotonin and calcium dynamics in the LSv. (A) Heatmap showing GRAB-5HT responses across individual attack trials during the resident-intruder test, aligned to attack onset (dashed line). (B) Mean Z-scored GRAB-5HT signal in the LSv aligned to attack onset (18 attack trials). (C) Z-scored GRAB-5HT signal quantified across four behavioral epochs: pre-attack (−10 to −5 s), approach (−5 to 0 s), attack (0 to 5 s), and disengagement (5 to 10 s). Friedman test, Friedman statistic = 9.800, *P* = 0.0203. Dunn’s multiple-comparisons test: pre-attack versus approach, *P* > 0.9999; pre-attack versus attack, *P* = 0.9051; pre-attack versus disengagement, *P* = 0.0090. (D) Heatmap showing RCaMP responses across individual attack trials during the resident-intruder test, aligned to attack onset (dashed line). (E) Mean Z-scored RCaMP signal in the LSv aligned to attack onset (18 attack trials). (F) Z-scored RCaMP signal quantified across four behavioral epochs: pre-attack (−10 to −5 s), approach (−5 to 0 s), attack (0 to 5 s), and disengagement (5 to 10 s). Friedman test, Friedman statistic = 9.533, *P* = 0.0230. Dunn’s multiple-comparisons test: pre-attack versus approach, *P* = 0.5901; pre-attack versus attack, *P* = 0.0201; pre-attack versus disengagement, *P* > 0.9999.

**Figure S8.**
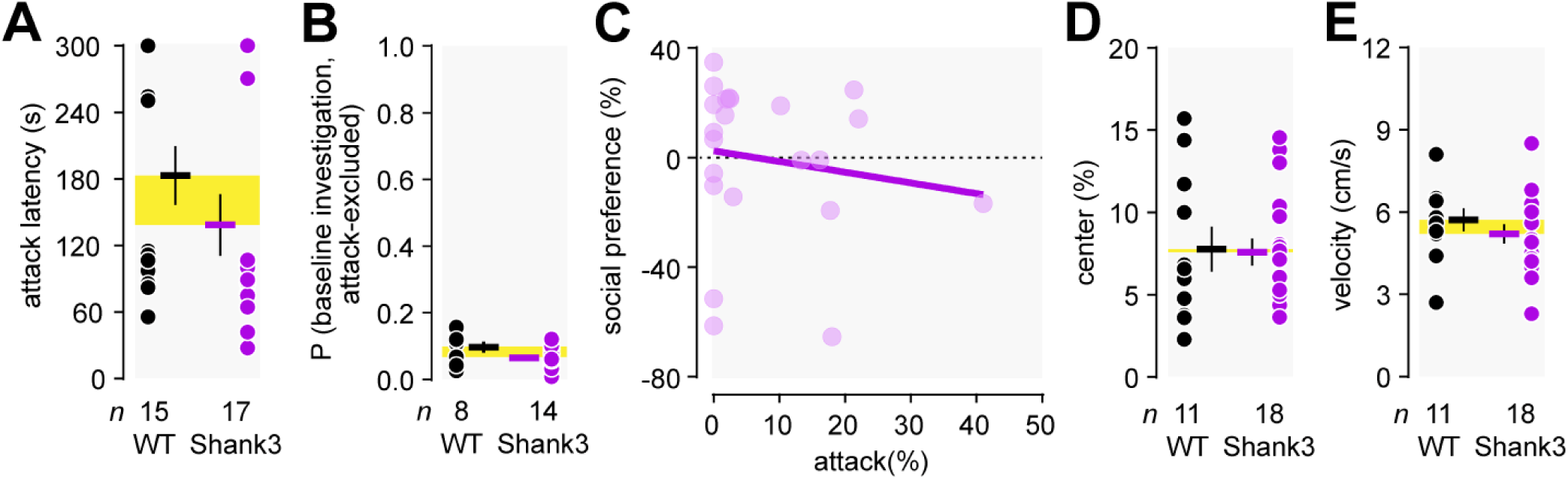
Behavioral characteristics of Shank3^+/−^ mice. (A) Attack latency in WT littermates and Shank3^+/−^ mice. Two-tailed Mann–Whitney test, U = 91.5, *P* = 0.1761. (B) Baseline investigation probability in WT and Shank3^+/−^ mice. The 10 s preceding attack onset were excluded from the baseline calculation. Two-tailed Mann–Whitney test, U = 31.5, *P* = 0.0982. (C) Correlation between social preference and attack percentage in Shank3^+/−^ mice. Two-tailed Spearman correlation, r_s_ = −0.1328, *P* = 0.5559. (D) Percentage of time spent in the center during the open field test in WT and Shank3^+/−^ mice. Two-tailed Mann–Whitney test, U = 93, *P* = 0.8079. (E) Velocity during the open field test in WT and Shank3^+/−^ mice. Two-tailed Mann–Whitney test, U = 72.5, *P* = 0.2420.

**Figure S9.**
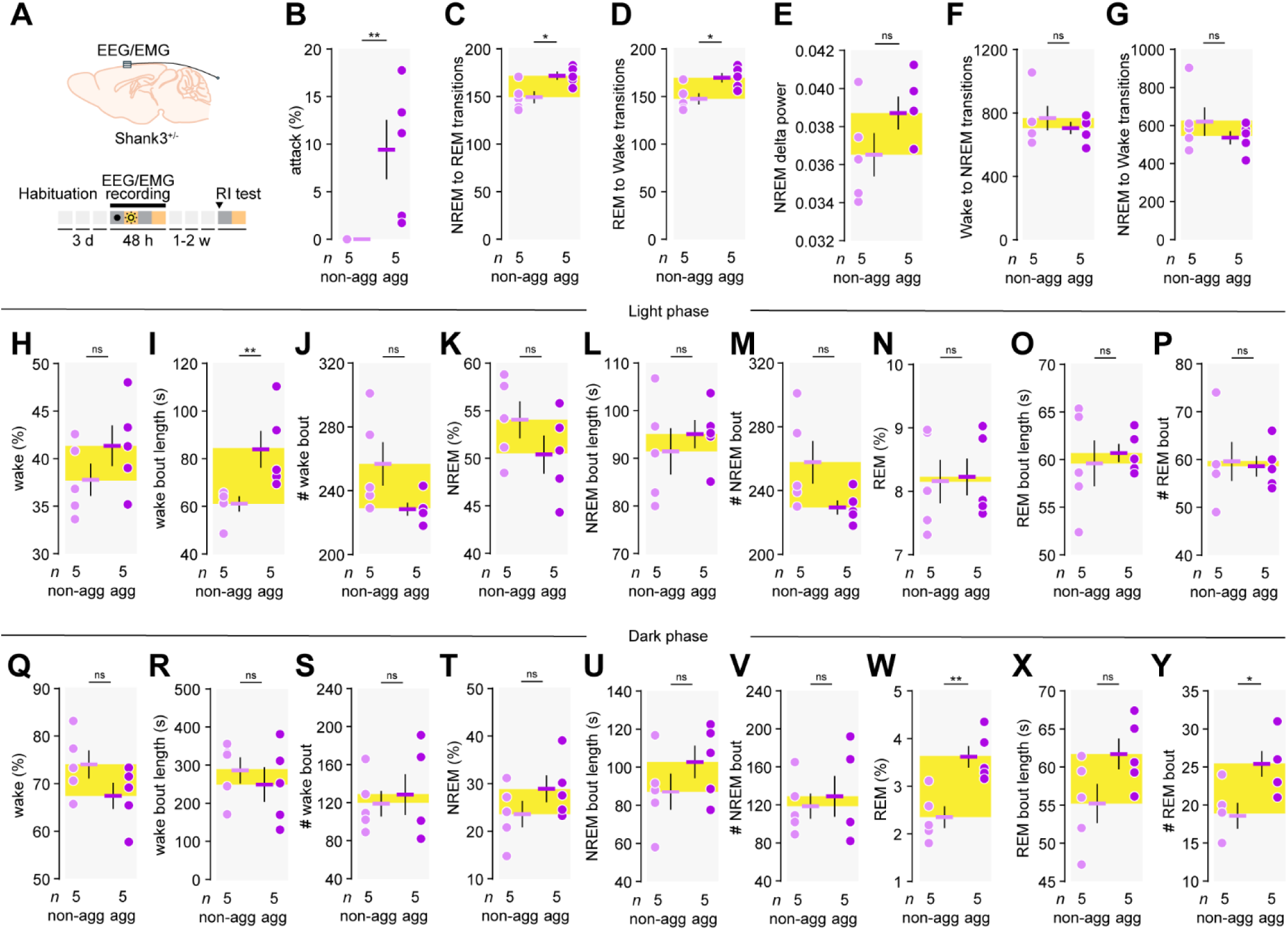
Sleep architecture in aggressive and non-aggressive Shank3^+/−^ mice. (A) Schematic of EEG/EMG implantation in Shank3^+/−^ mice and the experimental timeline. (B) Attack percentage in non-aggressive and aggressive Shank3^+/−^ mice. Two-tailed Mann–Whitney test, U = 0, *P* = 0.0079. (C) Number of NREM to REM transitions in non-aggressive and aggressive Shank3^+/−^ mice. Two-tailed Mann–Whitney test, U = 2.5, *P* = 0.0397. (D) Number of REM to wake transitions in non-aggressive and aggressive Shank3^+/−^ mice. Two-tailed Mann–Whitney test, U = 2, *P* = 0.0317. (E) NREM delta power in non-aggressive and aggressive Shank3^+/−^ mice. Two-tailed Mann–Whitney test, U = 6, *P* = 0.2222. (F) Number of wake to NREM transitions in non-aggressive and aggressive Shank3^+/−^ mice. Two-tailed Mann–Whitney test, U = 11, *P* = 0.8413. (G) Number of NREM to wake transitions in non-aggressive and aggressive Shank3^+/−^ mice. Two-tailed Mann–Whitney test, U = 9, *P* = 0.5476. (H-P) Sleep parameters during the light phase in non-aggressive and aggressive Shank3^+/−^ mice: (H) wake percentage, two-tailed Mann–Whitney test, U = 6, *P* = 0.2222, (I) wake bout length, two-tailed Mann–Whitney test, U = 0, *P* = 0.0079, (J) number of wake bouts, two-tailed Mann–Whitney test, U = 3.5, *P* = 0.0714, (K) NREM percentage, two-tailed Mann–Whitney test, U = 6, *P* = 0.2222, (L) NREM bout length, two-tailed Mann–Whitney test, U = 9, *P* = 0.5476, (M) number of NREM bouts, two-tailed Mann–Whitney test, U = 4, *P* = 0.0952, (N) REM percentage, two-tailed Mann–Whitney test, U = 11, *P* = 0.8413, (O) REM bout length, two-tailed Mann–Whitney test, U = 11, *P* = 0.8413, and (P) number of REM bouts, two-tailed Mann–Whitney test, U = 12, *P* = 0.9683. (Q-Y) Sleep parameters during the dark phase in non-aggressive and aggressive Shank3^+/−^ mice: (Q) wake percentage, two-tailed Mann–Whitney test, U = 6, *P* = 0.2222, (R) wake bout length, two-tailed Mann–Whitney test, U = 9, *P* = 0.5476, (S) number of wake bouts, two-tailed Mann–Whitney test, U = 12, *P* = 0.9524, (T) NREM percentage, two-tailed Mann–Whitney test, U = 7, *P* = 0.3095, (U) NREM bout length, two-tailed Mann–Whitney test, U = 7, *P* = 0.3095, (V) number of NREM bouts, two-tailed Mann–Whitney test, U = 12.5, *P* > 0.9999, (W) REM percentage, two-tailed Mann–Whitney test, U = 0, *P* = 0.0079, (X) REM bout length, two-tailed Mann–Whitney test, U = 5, *P* = 0.1508, and (Y) number of REM bouts, two-tailed Mann–Whitney test, U = 2, *P* = 0.0317.

**Figure S10.**
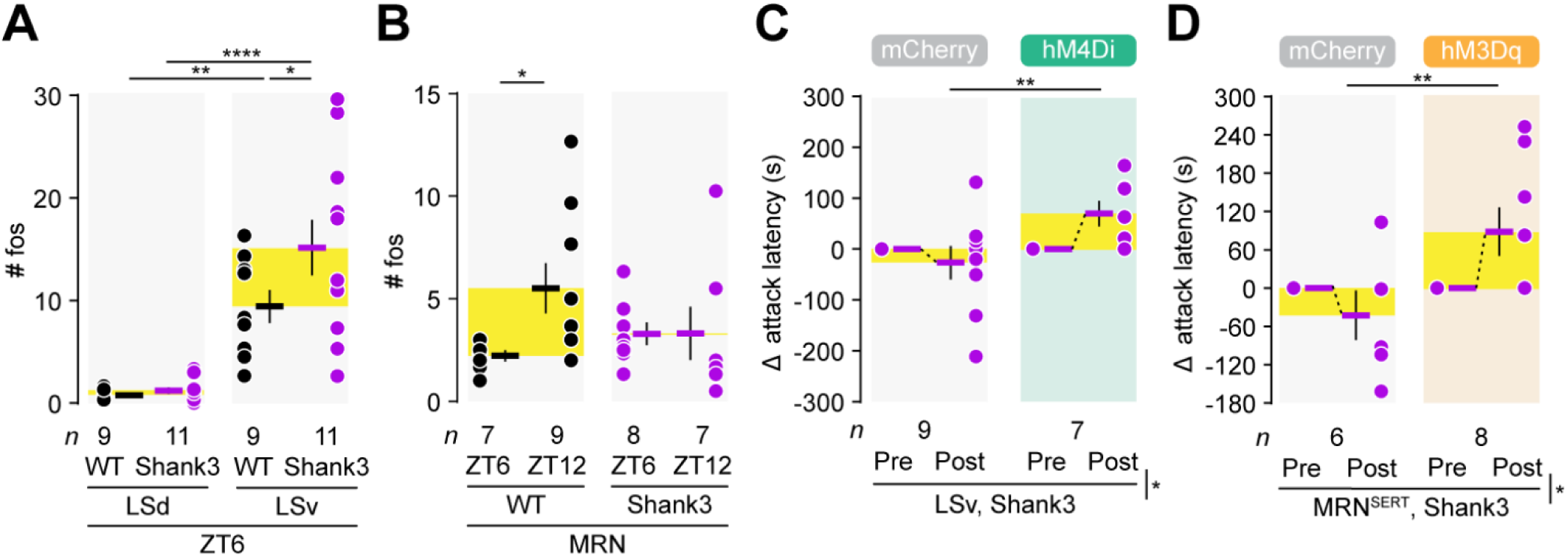
Shank3^+/−^ mice exhibit LSv hyperactivity, altered MRN serotonergic activity, and sensitivity to circuit manipulation. (A) Number of fos-positive cells in the LSd and LSv of WT and Shank3^+/−^ mice at ZT6. Two-way repeated-measures ANOVA: Subregion × Genotype interaction, F_1,18_ = 2.901, *P* = 0.1057; Subregion, F_1,18_ = 52.86, *P* < 0.0001; Genotype, F_1,18_ = 3.011, *P* = 0.0998. Šídák’s multiple-comparisons test: LSd WT vs. Shank3^+/−^, *P* = 0.9774; LSv WT vs. Shank3^+/−^, *P* = 0.0403; WT LSd vs. LSv, *P* = 0.0029; Shank3^+/−^ LSd vs. LSv, *P* < 0.0001. (B) Number of fos-positive cells in the MRN of WT and Shank3^+/−^ mice at ZT6 and ZT12. Two-way ANOVA: Time × Genotype interaction, F_1,27_ = 2.791, *P* = 0.1064; Genotype, F_1,27_ = 0.3263, *P* = 0.5725; Time, F_1,27_ = 2.893, *P* = 0.1004. Šídák’s multiple-comparisons test: WT ZT6 vs. ZT12, *P* = 0.0449; Shank3^+/−^ ZT6 vs. ZT12, *P* = 0.9997; ZT6 WT vs. Shank3^+/−^, *P* = 0.6971; ZT12 WT vs. Shank3^+/−^, *P* = 0.2251. (C) Change in attack latency in Shank3^+/−^ mice expressing mCherry or hM4Di in the LSv. Two-way repeated-measures ANOVA: Pre/Post × Group interaction, F_1,14_ = 5.042, *P* = 0.0414; Pre/Post, F_1,14_ = 0.9846, *P* = 0.3379; Group, F_1,14_ = 5.042, *P* = 0.0414. Šídák’s multiple-comparisons test: pre-test mCherry vs. hM4Di, *P* > 0.9999; post-test mCherry vs. hM4Di, *P* = 0.0072; mCherry pre- vs. post-test, *P* = 0.5898; hM4Di pre- vs. post-test, *P* = 0.0951. (D) Change in attack latency in Shank3^+/−^ mice expressing mCherry or hM3Dq in MRN^SERT^ neurons. Two-way repeated-measures ANOVA: Pre/Post × Group interaction, F_1,12_ = 5.598, *P* = 0.0357; Pre/Post, F_1,12_ = 0.6841, *P* = 0.4243; Group, F_1,12_ = 5.598, *P* = 0.0357. Šídák’s multiple-comparisons test: pre-test mCherry vs. hM3Dq, *P* > 0.9999; post-test mCherry vs. hM3Dq, *P* = 0.0054; mCherry pre- vs. post-test, *P* = 0.5495; hM3Dq pre- vs. post-test, *P* = 0.0615.

